# AMPLICOVER: *k*-mer-based annotation of sequence classes and tandem and palindromic arrays on sex chromosomes

**DOI:** 10.64898/2026.12.21.775858

**Authors:** Byung June Ko, Kateryna D. Makova

## Abstract

Telomere-to-telomere (T2T) assemblies now resolve complete sex chromosome sequences, yet no automated method annotates their sequence classes and repeat architecture. Here we present AMPLICOVER, a *k*-mer-based tool that, using an assembled X/Y or Z/W pair without gene or repeat annotations, annotates sequence classes—pseudoautosomal, homologous, single-copy, and ampliconic regions—from fractions of shared and single-copy *k*-mers. Ampliconic regions harbor multicopy gene families organized in tandem and palindromic arrays, and, to help study them, AMPLICOVER identifies tandem arrays with precise boundaries and unit coordinates, and individual palindrome arms within palindromic arrays, from the spatial distribution of multicopy *k*-mers. Applied to eight T2T sex chromosomes from cattle, human, mouse, and zebra finch, AMPLICOVER recovered sequence classes largely consistent with previous annotations. At nine well-studied tandem gene arrays, it met both array-boundary and repeat-unit-size criteria at every locus. AMPLICOVER also delineated individual arms of palindromic arrays reported by an alignment-based approach as fragmented overlapping inverted repeats. Across the eight sex chromosomes, it identified 896 tandem arrays and 12 palindromic arrays comprising 374 arms. It resolved the *DXZ4* macrosatellite on human X as 55 tandem units of about 3 kb and revealed previously undescribed arrangements, including *ITPRIPL1*-like and *PAK3*-like genes nested within palindromes on zebra finch Z, and alternative first exons of the testis-specific *Tslrn1* lncRNA within a tandem array and a *Spin2*/*Btbd35* gene cassette repeated across palindromic arms—both on mouse X. As T2T assemblies accumulate, AMPLICOVER enables systematic studies of sequence-class and repeat architecture and multicopy gene evolution on sex chromosomes across species.

## INTRODUCTION

Mammalian and bird sex chromosome pairs—X and Y, and Z and W, respectively—are thought to evolve from a pair of autosomes through the acquisition of a sex-determining locus and subsequent suppression of recombination (Charlesworth and Charlesworth 2000). Differentiated sex chromosomes typically contain several sequence classes: pseudoautosomal regions (PARs), non-PAR homologous regions (e.g., the human X-transposed region), single-copy ancestral regions, and multicopy ampliconic regions (Skaletsky et al. 2003). PARs are regions of the two sex chromosomes where recombination between them still occurs. Comparisons of PAR boundaries across species have revealed how the progressive suppression of recombination has shaped sex chromosome evolution in mammals and birds (Van Laere et al. 2008; Zhou et al. 2014; Shearn et al. 2020). Single-copy ancestral regions, which are nonrecombining remnants of the original autosomal pair (Makova et al. 2024), harbor broadly expressed, dosage-sensitive genes that have preferentially survived Y and W chromosome degeneration (Bellott and Page 2021). Multicopy ampliconic regions include tandem and palindromic arrays as well as other large segmental duplications. Gene families expressed predominantly in the testis have independently expanded in these regions on mammalian X and Y chromosomes and the chicken Z chromosome (Bellott et al. 2010; Soh et al. 2014; Hughes et al. 2020). Because of these different evolutionary histories and gene composition across sequence classes, accurately identifying their boundaries is a prerequisite for comparative studies of sex chromosome evolution. However, existing approaches rely on separate procedures for different sequence classes and often require additional data such as sequencing reads or gene and repeat annotations (Smeds et al. 2014; Rhie et al. 2023; Makova et al. 2024; Hebbar et al. 2026).

Despite extensive gene loss due to lack of interchromosomal recombination (Bachtrog 2013), mammalian Y chromosomes undergo intrachromosomal recombination and gene conversion (Rozen et al. 2003) that may help preserve their multicopy genes in ampliconic regions. Such gene conversion leads to high sequence identity between long repeats within ampliconic regions and has hindered both their assembly and structural characterization. Advances in long-read sequencing and assembly algorithms have recently enabled telomere-to-telomere (T2T) assemblies of sex chromosomes across multiple mammalian and one avian species, fully resolving the complex repeat structures of ampliconic regions (Rhie et al. 2023; Makova et al. 2024; Formenti et al. 2026; Ko et al. 2026). Although these structures can now be resolved down to individual gene copies, there is still no automated approach to systematically characterize their structural organization.

Multicopy genes on sex chromosomes can be embedded within repeated DNA segments that vary in length, copy number, and orientation. When these segments form tandem arrays of direct repeats, expansion or contraction of the arrays can increase or decrease the gene copy number within them (Hallast et al. 2023). Copies of these segments can also occur in alternating orientations, forming a palindromic array (Chang et al. 2013; Hughes et al. 2020). On ruminant Y chromosomes, even gene copies located on widely separated arms within the same palindromic array undergo homogenization (Ko et al. 2026). Previous studies have identified repeat units within tandem arrays on sex chromosomes by manually inspecting dot plots or using locus-specific reference sequences as queries (Jain et al. 2018; Lucotte et al. 2018; Hallast et al. 2023). For palindromic arrays, sequence homology can extend across multiple arms, and alignment endpoints may reflect structural variant breakpoints rather than individual arm boundaries, making their manual identification challenging.

*K*-mers, substrings of length *k* in nucleotide sequences, have been used to identify sex chromosome sequences based on their abundance and sharing. To identify Y chromosome sequences, RecoverY (Rangavittal et al. 2018) uses *k*-mer abundance in Y-enriched sequencing libraries to classify reads, whereas DiscoverY (Rangavittal et al. 2019) combines *k*-mer sharing between sexes with male sequencing depth to classify contigs. More recently, SCINKD has enabled the identification of candidate sex chromosomes from a single diploid genome assembly based on the density of haplotype-specific *k*-mers (Pinto et al. 2026). Other *k*-mer-based approaches identify sex-linked sequences by detecting *k*-mers absent from female reads (YGS (Carvalho and Clark 2013), specific to one sex in group comparisons (KmerGO (Wang et al. 2020; Liu et al. 2025)), or associated with sex across multiple individuals (kmersGWAS (Voichek and Weigel 2020; Smith et al. 2026), with the latter incorporated into workflows such as SexFindR (Grayson et al. 2022). Beyond sex chromosome identification, patterns of *k*-mer abundance and sharing within and between sex chromosomes can also help rapidly characterize their internal organization. However, no automated tool specialized for sex chromosome analysis annotates sequence classes and identifies tandem arrays and individual palindrome arms within palindromic arrays.

Here, we present AMPLICOVER, a *k*-mer-based tool that automatically annotates sequence classes and identifies tandem arrays and individual palindrome arms within palindromic arrays directly from an assembled pair of sex chromosomes (X/Y or Z/W) without prior gene or repeat annotations. AMPLICOVER uses the proportions of shared and single-copy *k*-mers to distinguish sequence classes and the spatial distribution of multicopy *k*-mers to resolve individual tandem repeat units and palindrome arms. Sequence alignments further refine sequence classes and the boundaries of tandem repeat units and palindrome arms. We evaluated AMPLICOVER on eight T2T sex chromosomes from cattle, human, mouse, and zebra finch and investigated several instances in which tandem and palindromic arrays contribute to the organization and expansion of multicopy gene families.

## RESULTS & DISCUSSION

### AMPLICOVER annotates sequence classes and identifies tandem and palindromic arrays on sex chromosomes

To annotate sequence classes and identify tandem and palindromic arrays in sex chromosome assemblies, we developed AMPLICOVER (**Fig. 1a**). AMPLICOVER takes as input the assemblies of a heterogametic sex chromosome pair (X/Y or Z/W) and the *k*-mer counts computed by Meryl (Rhie et al. 2020) separately for each chromosome. AMPLICOVER has three modules: (1) Sequence Class; (2) Tandem Array; and (3) Palindromic Array.

**Figure 1.**
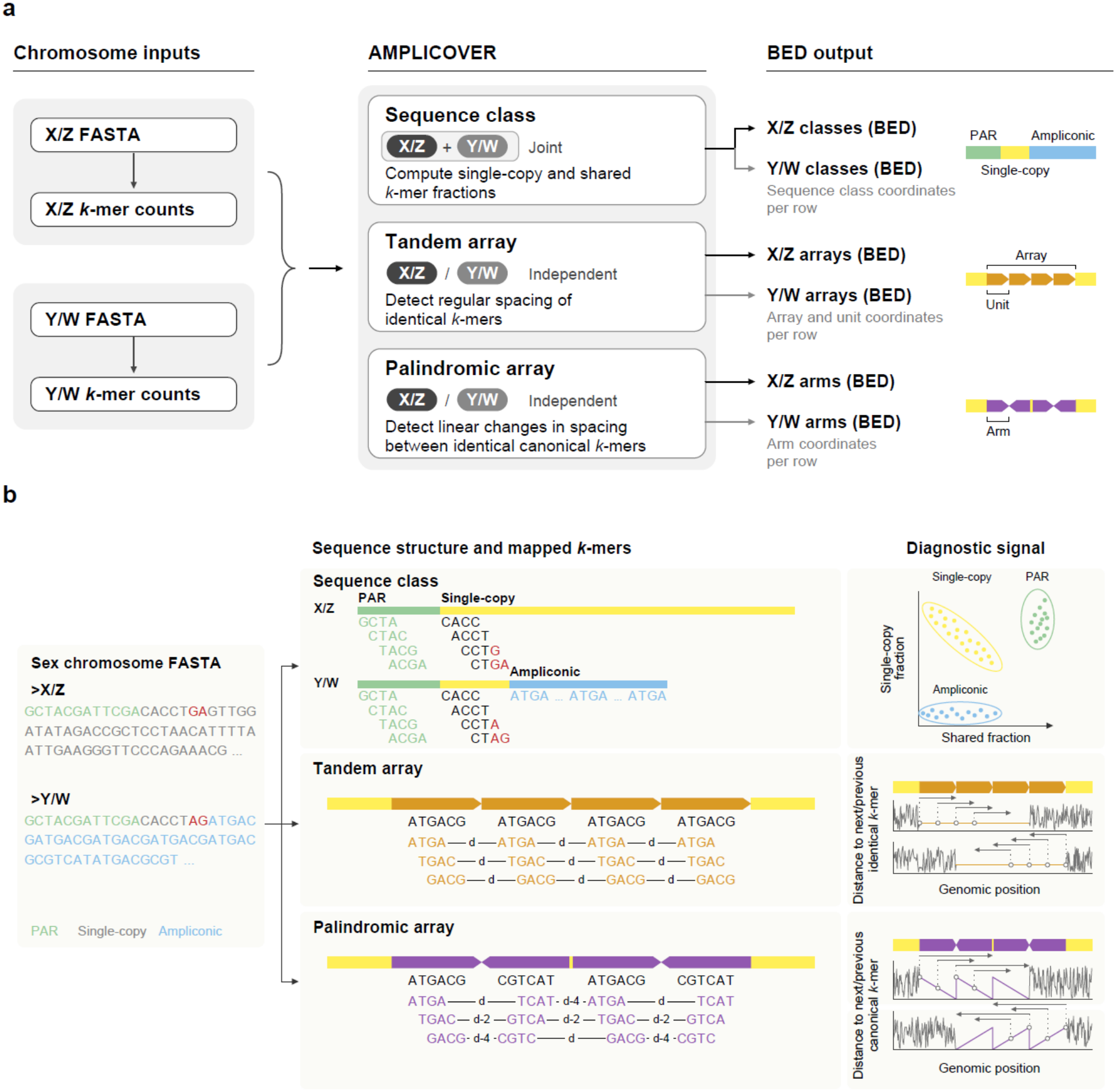
AMPLICOVER workflow for sequence class annotation and detection of tandem and palindromic arrays on sex chromosomes. **a,** Overview of the AMPLICOVER workflow. AMPLICOVER uses the FASTA sequences of both sex chromosomes (X and Y, or Z and W) and their chromosome-specific *k*-mer counts to annotate pseudoautosomal regions (PARs), non-PAR homologous regions, single-copy regions, and ampliconic regions. It analyzes each chromosome independently for tandem and palindromic arrays. Output BED files report the coordinates of sequence class intervals, tandem arrays, and their individual repeat units, and individual arms of palindromic arrays. **b**, Diagnostic *k*-mer patterns. Overlapping *k*-mers (shown here as 4-mers) illustrate these patterns in each sequence class, in a tandem array with four repeat units, and in a palindromic array with four arms. Sequence classes differ in the fraction of single-copy *k*-mers and the fraction of *k*-mers shared between the two chromosomes. Both fractions are high in PARs. Single-copy regions have a high single-copy fraction and a low shared fraction, whereas ampliconic regions have a low single-copy fraction. In a tandem array, corresponding 4-mers in successive units are separated by a constant distance (*d*). In a palindromic array, corresponding 4-mers occur in reverse order and as reverse complements in adjacent arms. With the canonical 4-mers shown here, a sequence and its reverse complement (e.g., ATGA and TCAT) are treated as the same *k*-mer. Moving the 4-mer start position one base along one arm moves its counterpart one base in the opposite direction, changing the distance between them by two bases (*d*, *d* − 2, *d* − 4).

Its Sequence Class module distinguishes *PARs*, *non-PAR homologous regions* (non-PAR regions with high sequence identity), *single-copy regions* (most of which are ancestral regions outside of PARs), and *ampliconic regions*. PARs are regions where the paired sex chromosomes recombine during meiosis (Raudsepp and Chowdhary 2015) and thus have nearly 100% sequence identity, similar to two autosomal haplotypes. Non-PAR homologous regions, present on some sex chromosomes, share high sequence identity between the two sex chromosomes outside PARs, as seen in the human X-transposed region on the Y, which exhibits 99% sequence identity to the homologous region on the X chromosome (Skaletsky et al. 2003). Single-copy regions predominantly contain sequences present once within a chromosome and include ancestral regions (Makova et al. 2024), also known as X-degenerate regions on the Y chromosome (Skaletsky et al. 2003), derived from the autosomes from which the sex chromosomes evolved. Ampliconic regions contain duplicated sequences present in two or more copies within the same chromosome (Skaletsky et al. 2003; Makova et al. 2024).

To assign sequence classes, AMPLICOVER’s Sequence Class module uses two measures: the fraction of single-copy *k*-mers on each chromosome and the fraction of *k*-mers shared between the two chromosomes (**Fig. 1b**). Due to their high sequence identity, PARs show high fractions of shared *k*-mers between the two sex chromosomes. Non-PAR homologous regions also show high fractions of shared *k*-mers due to recent recombination suppression or transposition between sex chromosomes, although these fractions may be lower than in PARs owing to sequence divergence. Single-copy regions show relatively high fractions of single-copy *k*-mers and low fractions of shared *k*-mers due to divergence or loss of homologous sequences. Ampliconic regions show low fractions of single-copy *k*-mers, reflecting repeated sequences within the same chromosome, and generally low fractions of shared *k*-mers due to amplification of chromosome-specific sequences.

AMPLICOVER’s Tandem Array module identifies tandem arrays by detecting regular spacing between identical *k*-mers (**Fig. 1b**). AMPLICOVER’s Palindromic Array module identifies palindromic arrays when the distance to the next or previous occurrence of the same canonical *k*-mer changes linearly with genomic position across palindromic arms (**Fig. 1b**). AMPLICOVER reports the genomic coordinates of each sequence class, each tandem array and its individual repeat units, and each arm of a palindromic array in BED format.

In addition to tandem arrays and palindromic arrays, sex chromosomes may contain single palindromes and other ampliconic regions (Ko et al. 2026). We identified single palindromes (i.e., palindromes outside of arrays) using a previously published alignment-based tool PALINDROVER (Makova et al. 2024) (except in human, for which we used published palindrome annotations (Rhie et al. 2023). We also annotated ‘other ampliconic’ regions by subtracting tandem and palindromic array and single palindrome annotations from ampliconic regions initially annotated from the Sequence Class module (**Table S1**).

We applied AMPLICOVER to eight high-quality sex chromosome assemblies comprising the X and Y chromosomes of cattle (Ko et al. 2026), human (Nurk et al. 2022; Rhie et al. 2023), and mouse (Liu et al. 2024; Li et al. 2026), and the Z and W chromosomes of zebra finch (Formenti et al. 2026)(**Fig. 2**, **Table S2**). Seven of the eight assemblies were gap-free and had telomeric repeats at both ends (i.e., telomere-to-telomere assemblies). The zebra finch Z chromosome contained seven gaps at four sites (total length 215.4 kb; **Table S2**).

**Figure 2.**
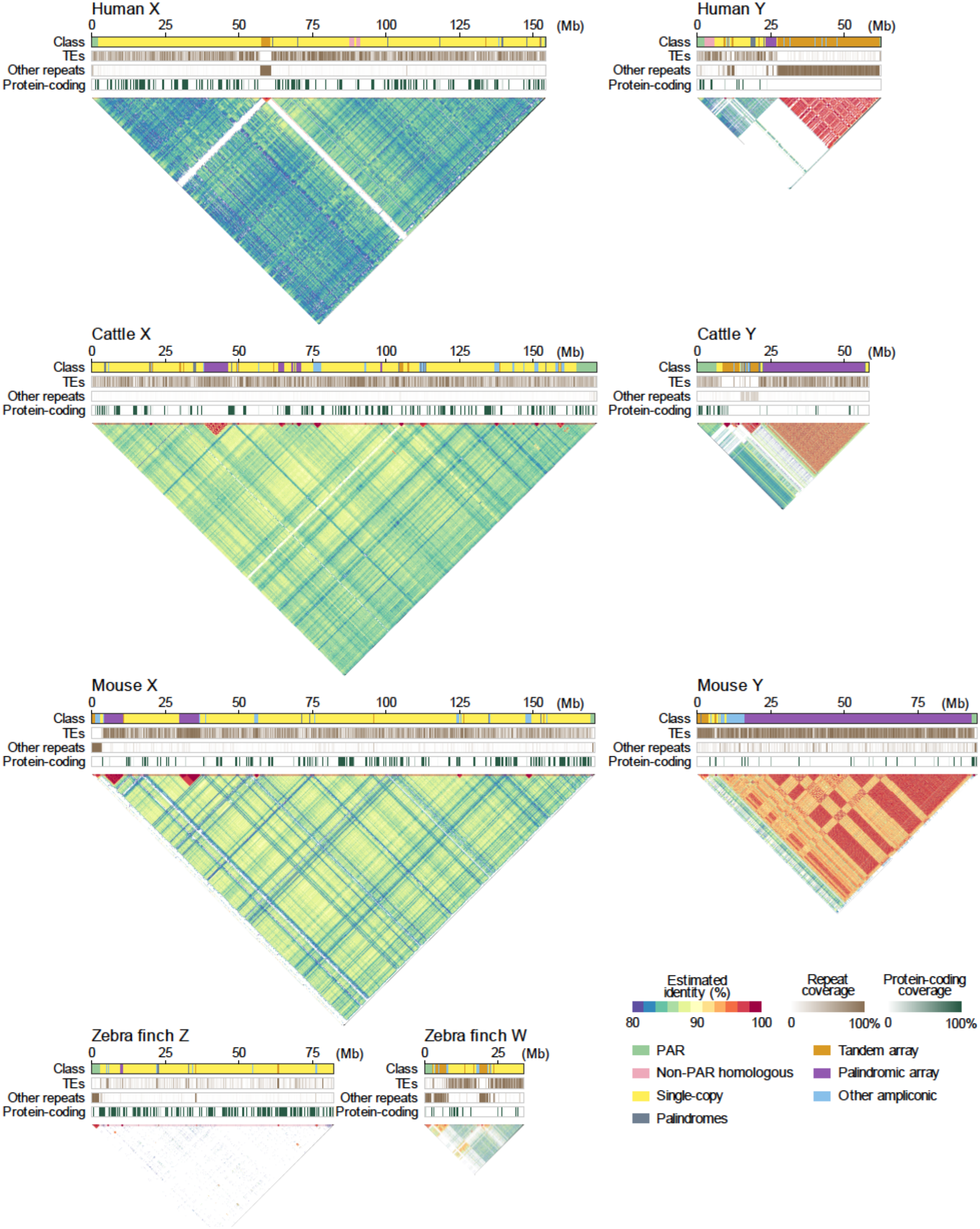
Sequence organization of eight sex chromosomes. Sequence similarity dot plots are colored by estimated sequence identity. Chromosome tracks show sequence classes and coverage of transposable elements (TEs), other repeats (Other Repeats, including satellite and simple/tandem repeats, low-complexity sequences, RNA-associated annotations, and unclassified or uncertain repeats), and protein-coding genes in 10-kb windows. Sequence classes comprise pseudoautosomal regions (PAR), non-PAR homologous regions, single-copy regions, tandem arrays, palindromic arrays, palindromes outside arrays (Palindromes), and other ampliconic regions. TEs include LINEs, SINEs, LTR elements, DNA transposons (including MITEs), rolling-circle elements, and other retrotransposons.

Across all eight sex chromosomes, AMPLICOVER’s Sequence Class module distinguished PAR, single-copy, and ampliconic regions by their characteristic combinations of single-copy and shared *k*-mer fractions (**Fig. 3a**). It identified PARs ranging from 1.16 Mb in mouse to 6.81 Mb in cattle sex chromosomes. Human sex chromosomes contain a second PAR (Freije et al. 1992; Skaletsky et al. 2003), which AMPLICOVER also identified (**Fig. 2**). Non-PAR homologous regions (**Figs. 2 and S1a**) were detected only in human, where they spanned 3.38 Mb on the Y and 3.59 Mb on the X, covering 99.9% and 91.4% of the X-transposed region on the Y and of its progenitor on the X, respectively, as annotated in previous publications (Rhie et al. 2023; Makova et al. 2024). Single-copy regions accounted for most of each mammalian X chromosome (75.7% to 91.7%) and the zebra finch Z chromosome (89.0%), whereas ampliconic regions accounted for most of each mammalian Y chromosome, covering 69.7% of the human Y, 81.1% of the cattle Y, and 94.8% of the mouse Y. In contrast, on the zebra finch W, single-copy regions were the largest class (57.5%), although ampliconic regions occupied a larger fraction of the W than of the Z (34.5% versus 7.3%; **Fig. S1a; Table S2**). Avian W chromosomes vary in size across species (Rutkowska et al. 2012), potentially owing to the accumulation of transposable elements (Peona et al. 2021) and the expansion of satellite DNA (Huang et al. 2022). Whether the expansion of ampliconic regions also contributes to this variation, as observed on mammalian Y chromosomes, warrants further investigation.

**Figure 3.**
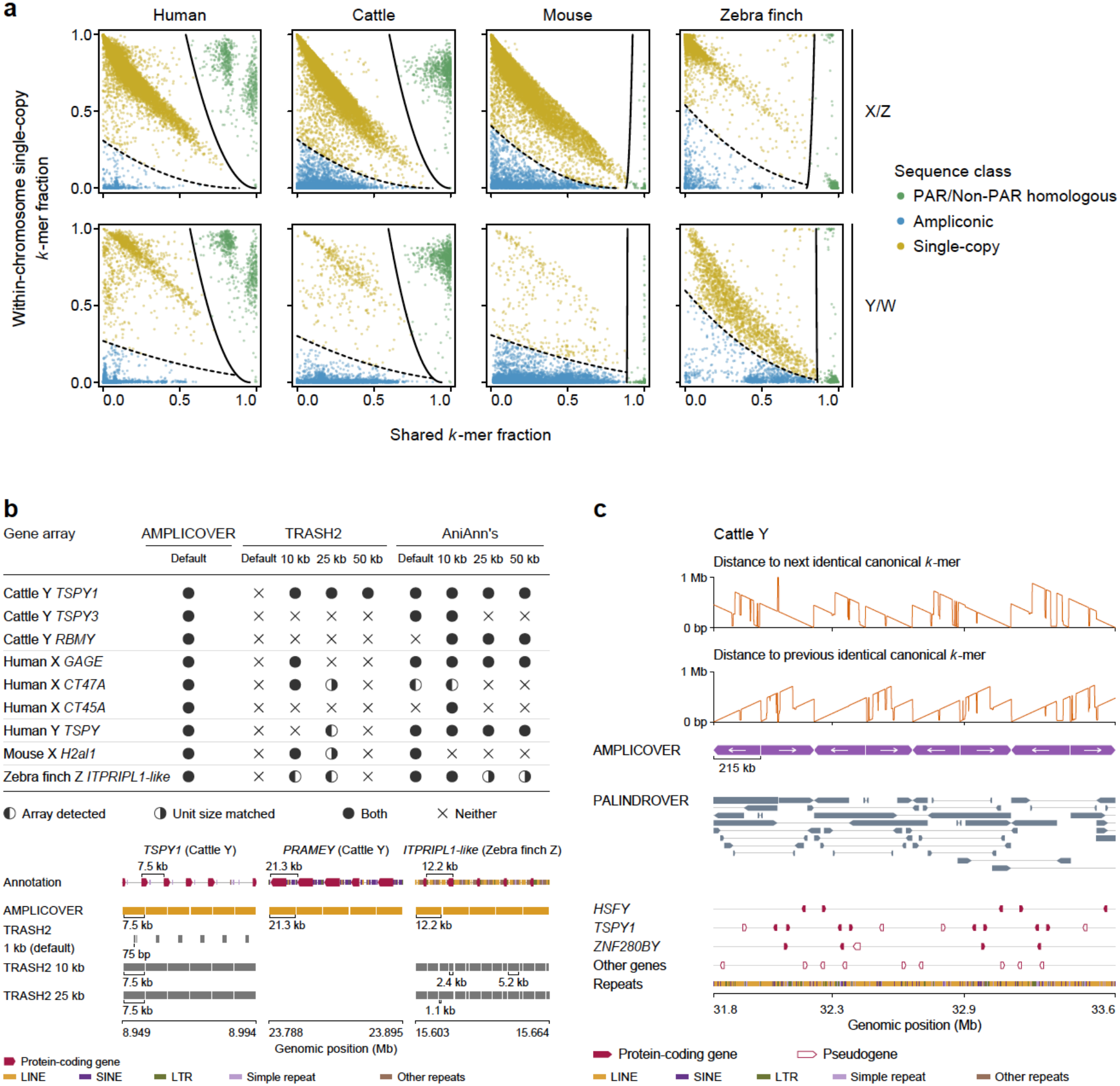
Evaluation of AMPLICOVER sequence classification and tandem and palindromic array identification. **a**, *k*-mer-based sequence classification. Shared and within-chromosome single-copy *k*-mer fractions in 10-kb windows across eight sex chromosomes, colored by AMPLICOVER classification. Solid lines separate PAR/Non-PAR homologous regions from the other classes, dashed lines separate single-copy and ampliconic regions (see Methods for details). **b**, Tandem gene-array detection. Comparison of AMPLICOVER, TRASH2, and AniAnn’s at gene arrays described in the literature (Hughes et al. 2020; Olagunju et al. 2024; Miga et al. 2020; Rhie et al. 2023; Ellis et al. 2011; Morris et al. 2006; Soh et al. 2014; Antipov et al. 2026) (**Table S3**). Array detection requires ≥50% minimum reciprocal overlap with the benchmark interval, and unit-size agreement requires ≤5% difference from the median gene-start spacing. Left-filled, right-filled and filled circles indicate array detection, unit-size agreement and both, respectively. Crosses indicate neither. TRASH2 was used for benchmarking with maximum unit sizes of 1 kb (default), 10 kb, 25 kb and 50 kb, and AniAnn’s with central window sizes of 2 kb (default), 10 kb, 25 kb and 50 kb. **c**, Palindromic array identification. A cattle Y array showing canonical *k*-mer distance signals and arm identification from AMPLICOVER and PALINDROVER, alongside gene and repeat annotations.

Within ampliconic regions, we identified tandem arrays on all eight chromosomes analyzed (**Figs. 2 and S1a**; **Table S2**). Tandem arrays occupied less than 3% of each X or Z chromosome (1.78-5.08 Mb per chromosome), whereas they occupied 4.1%-56.8% of the Y and W chromosome lengths (3.90-35.49 Mb per chromosome). Large tandem arrays occupied the distal portion of the human Y chromosome, consistent with previous descriptions of Yq12 (Rhie et al. 2023). The zebra finch W contained 229 tandem arrays spanning 7.23 Mb (21.4% of the chromosome) but lacked a large terminal tandem-array block comparable to human Yq12 (**Fig. 2**).

Palindromic arrays were present on six chromosomes analyzed—all but the human X and zebra finch W. The cattle X, mouse X, and zebra finch Z chromosomes contained six, two, and one palindromic arrays, respectively, covering 0.5%-7.8% of chromosome length (0.45-13.36 Mb per chromosome; **Figs. 2 and S1a**; **Table S2**). Each mammalian Y chromosome analyzed contained a single palindromic array, covering 3.73 Mb (6.0%) in human, 33.98 Mb (58.1%) in cattle, and 77.35 Mb (81.2%) in mouse. On the human Y, the detected array (coordinates 23.21-26.95 Mb) comprised six palindromic arm segments, including three original palindrome arm segments corresponding to previously annotated Q7.7 and Q8 (Makova et al. 2024) and three additional mapped segments covering 59.2%-100% of the three palindrome arms. Together, these segments occupied 52.5% of the array span (**Fig. S2**). These segments overlap previously described amplicons shared between palindromes (Rhie et al. 2023) and contain the *DAZ* and *BPY2* genes, as well as the *PRY*, *CDY,* and *RBMY* pseudogenes (**Fig. S2**). In cattle and mouse, the palindromic arrays identified here extended along Yq, where previous studies described numerous palindromes (Chang et al. 2013; Soh et al. 2014; Liu and Chang 2019; Hughes et al. 2020).

Palindromes outside arrays (labeled Palindromes in **Figs. 2 and S1a**) were present on all eight chromosomes and spanned 0.26-3.60 Mb (0.5%-3.3%) in total per chromosome. Other ampliconic regions spanned 0.24-13.00 Mb (0.2%-12.3%) across the eight chromosomes, with the highest proportion on zebra finch W (**Table S2**).

### Evaluation of AMPLICOVER

We evaluated the sequence classifications produced by AMPLICOVER against previously published sex chromosome annotations. On both the X and Y chromosomes, the PAR boundaries identified by AMPLICOVER differed from the published boundaries (Makova et al. 2024; Ko et al. 2026) by a maximum of 155 bp in cattle and 36 bp in human. In mouse and zebra finch, to compare with AMPLICOVER, we estimated PAR boundary positions using read depth, read clipping, and heterozygosity from separate mappings to each haploid assembly, along with LASTZ (Harris 2007) alignments between the two sex chromosomes in each species (Ko et al. 2026) (see Methods). AMPLICOVER identified the mouse X PAR boundary exactly (0-bp difference, at coordinate 169.826 Mb). On mouse Y, the PAR annotated by AMPLICOVER extended 4.3 kb beyond the edge of the LASTZ alignment block, with 99.6% sequence identity to mouse X (**Fig. S3**). In this region, segmental duplications reduced read depth to levels indistinguishable from haploid coverage and eliminated the heterozygosity signal, leaving the alignment as the only basis for estimating the boundary. Its exact position therefore remains uncertain, which makes a direct comparison between the two methods difficult (**Fig. S3**). Nevertheless, unlike the alignment-based approach, AMPLICOVER identified a single continuous PAR in this region on mouse Y without manual intervention. In zebra finch, neither read mapping nor LASTZ alignments resolved the exact PAR boundary on either sex chromosome. Sequence identity between the Z and W chromosomes appeared to decline gradually near the putative PAR boundary, making it difficult to identify a sharp transition in the LASTZ alignments. On the Z, for example, annotated repeats covered 99.91% of the first 2.5 Mb. Read depth began to decline near 2.725 Mb, whereas the density of heterozygous variant calls remained high up to 3.370 Mb, making the PAR boundary uncertain. AMPLICOVER placed the Z boundary at 2.824 Mb, between these two positions (**Fig. S4**). Although the precise boundaries of meiotic recombination remain unknown, AMPLICOVER used *k*-mer sharing (augmented with Minimap2 (Li 2018) alignments, see Methods) to identify regions of high sequence identity between the paired sex chromosomes. This approach yielded one continuous candidate PAR on each chromosome, even across duplicated and satellite-rich intervals where read-based signals were inconclusive.

Compared with the published annotation of the human sex chromosomes (Rhie et al. 2023; Makova et al. 2024), AMPLICOVER yielded similar sequence-class proportions on the X (**Fig. S1b**). On the Y, AMPLICOVER assigned satellite regions to tandem arrays and ancestral regions to single-copy regions, with a larger fraction designated as single-copy than in the previous annotation (approximately 20% versus 11.1%, **Fig. S1b**). On the human Y, AMPLICOVER classified 4.26 Mb as single-copy, whereas a previous annotation classified it as ampliconic (Makova et al. 2024). Re-evaluating this 4.26-Mb discordant sequence with the prior study’s sliding-window BLAST protocol (5-kb windows, 2-kb step (Camacho et al. 2009; Makova et al. 2024) showed that only 0.33 Mb (7.7%) had direct multicopy homology support, whereas 3.92 Mb (92.0%) was classified as ampliconic through gap-merging and interval-filling rules (see Methods). In the two largest discordant intervals—1.65 Mb (at 7.29–8.94 Mb) and 1.04 Mb between palindromes Q3 and Q4 (at 17.32–18.36 Mb, annotated as X-degenerate by (Rhie et al. 2023))—scattered BLAST hits covered only 8.4% (0.14 Mb) and 1.9% (19.8 kb) of each region, with the remaining sequence absorbed by up to 100-kb gap merging and gene-free interval filling. Thus, although AMPLICOVER can miss isolated divergent fragments, more than 90% of the discrepancy with the prior annotation reflects gap merging and interval filling rather than direct multicopy homology (**Note S1**). The remaining discrepancy may partly reflect ancient duplications within ampliconic regions whose copies have diverged enough to escape detection by exact *k*-mer matching and are thus annotated as single-copy by AMPLICOVER.

We benchmarked tandem array detection at nine loci containing well-studied tandem gene arrays across species (**Table S3**), assessing two criteria: (1) reciprocal overlap score calculated from the start and end coordinates of predicted arrays and intervals defined by annotated genes, with boundaries refined using LASTZ alignments, and (2) agreement with the expected repeat unit size based on repeated gene annotations (see Methods). These included cattle *TSPY1* and *RBMY* (Hughes et al. 2020) and *TSPY3* (Olagunju et al. 2024), human *GAGE*, *CT47A* and *CT45A* (Miga et al. 2020), and *TSPY* (Rhie et al. 2023), mouse *H2al1* (Ellis et al. 2011), and zebra finch *ITPRIPL1*-like arrays (Antipov et al. 2026). AMPLICOVER met both criteria at all nine loci (**Fig. 3b and Table S3**). Among the nine loci, the overlap score exceeded 90% in eight arrays and was 88.9% at the human *CT47A* array (**Table S3**). Repeat unit size differed from the expected spacing by less than 0.1% in all nine regions.

To further evaluate AMPLICOVER’s Tandem Array module, we compared it with TRASH2 (Wlodzimierz et al. 2023) and AniAnn’s (Sweeten et al. 2026), *k*-mer-based tools for *de novo* annotation of tandem repeat arrays. Both tools missed some of the nine arrays under default settings (**Fig. 3b**), and thus we varied the maximum allowed unit size in TRASH2 and the central window size in AniAnn’s. TRASH2 met the array-overlap and unit-size criteria used in the benchmark at none of the nine loci with its default setting, which allowed repeat units up to 1 kb, in 4 of 9 with the maximum allowed unit size increased to 10 kb, and in 1 of 9 at each of the 25-kb and 50-kb settings (**Fig. 3b and Table S3**). AniAnn’s met the array-overlap and unit-size criteria in 6 of 9 loci with its default central window size of 2 kb, in 7 of 9 with a 10-kb window, and in 4 of 9 at each of the 25-kb and 50-kb window sizes (**Fig. 3b and Table S3**). We also noticed that sequence interruptions or changes in repeat orientation affected array detection and boundary delineation across tools for cattle *PRAMEY* (Hughes et al. 2020), mouse *Rbmy* (Soh et al. 2014), and mouse *Rhox2* (Morris et al. 2006) (**Fig. S5**). These cases show that tandem array boundaries can vary across tools depending on how they handle sequence interruptions (e.g., insertions or deletions) and changes in repeat orientation.

AMPLICOVER targets tandem arrays with larger repeat units in sex-chromosome ampliconic regions: it measures *k*-mer distance signals at single-base resolution and detects periodicity independently for each array, allowing it to recover arrays with a broad range of unit lengths (minimum annotated unit length of 50 bp) under default settings. AniAnn’s enables rapid detection of large satellite arrays but does not provide precise unit boundaries. Whole-chromosome analysis of human Y under default settings required 2.5 CPU-min (0.042 CPU-h) for AniAnn’s, compared with 1.5 CPU-h for AMPLICOVER and 39.4 CPU-h for TRASH2. Both AniAnn’s and AMPLICOVER detected the extensive satellite arrays on the human Y, whereas TRASH2 failed to detect arrays in most of this region (**Fig. S6**). At the cattle Y centromere, however, TRASH2 outperformed AMPLICOVER: TRASH2 resolved centromeric repeat units cleanly, whereas AMPLICOVER annotated the region but produced poorer unit-level calls (**Fig. S7**). This result is consistent with the TRASH framework, developed for *de novo* annotation of tandem repeats and higher-order repeat structures, and demonstrated to perform well on centromeric satellite arrays (Wlodzimierz et al. 2023).

We also evaluated AMPLICOVER against PALINDROVER, an alignment-based tool we previously developed to detect palindromes (Makova et al. 2024). For the two mouse palindromic arrays (one on the X and one on the Y) detected by AMPLICOVER here, PALINDROVER annotations covered only a small fraction of the arm sequence identified by AMPLICOVER. This fraction was 6.0% in a mouse X array (29.99-36.74 Mb) and 10.4% in the mouse Y array (16.07-93.42 Mb; **Fig. S8**). In the 31.8–33.6 Mb interval of the cattle Y palindromic array, AMPLICOVER delineated eight arms ranging from 205.6 to 266.7 kb, based on distances to the nearest previous and next occurrences of the same canonical *k*-mer. PALINDROVER reported 35 inverted-repeat pairs overlapping this interval, with individual arms ranging from 8.1 to 377.8 kb. These annotations were highly fragmented, overlapped, and did not clearly delineate arm boundaries (**Fig. 3c**). AMPLICOVER uses the distance to the nearest occurrence of the same canonical *k*-mer in each direction, limiting the contribution of more distant matches when a sequence occurs in multiple copies. This restriction may explain why arm boundaries were clearly delineated in the cattle Y array despite the many possible pairwise matches among arms. On the human Y, AMPLICOVER identified three additional homologous segments (167.1-448.8 kb), two corresponding to Q7.7 and one to Q8, and therefore called the region a palindromic array. This arrangement differed from the typical palindromic arrays observed on the cattle Y chromosome and at other loci, where a single arm type was repeated throughout the array (**Fig. S2**).

### Biological discoveries using AMPLICOVER

Across the eight sex chromosomes, AMPLICOVER identified 896 tandem arrays and 12 palindromic arrays (**Table S2**). Of the tandem arrays, 55 contained copies of genes from the same family in at least two repeat units, with those units accounting for at least half of the array units (**Table S4**).

AMPLICOVER identified tandem arrays associated with protein-coding genes, pseudogenes and noncoding transcripts, including established repeat structures and arrangements not explicitly described in the previous literature. On human X, it delineated, without a predefined repeat library, the *DXZ4* macrosatellite overlapping the *DANT1* gene as a 165.8-kb array containing 55 repeat units of approximately 3 kb (**Fig. 4a**). On mouse X, AMPLICOVER identified a 12.4-kb tandem array with a predominant repeat unit size of 1.35 kb, containing seven complete annotated *Cdc20*-derived processed pseudogenes with spacing between copies of 1.35-1.38 kb (**Fig. 4b**). These pseudogenes were already known to form a multicopy family on the mouse X chromosome (Sisu et al. 2020), but their tandem organization had not been explicitly described. Tandem arrays also contribute to transcriptome diversity. At the mouse X-linked testis-specific long noncoding RNA gene *Tslrn1*, AMPLICOVER identified a 6.6-kb array containing alternative first exons from 11 annotated transcript models (**Fig. 4c**).

**Figure 4.**
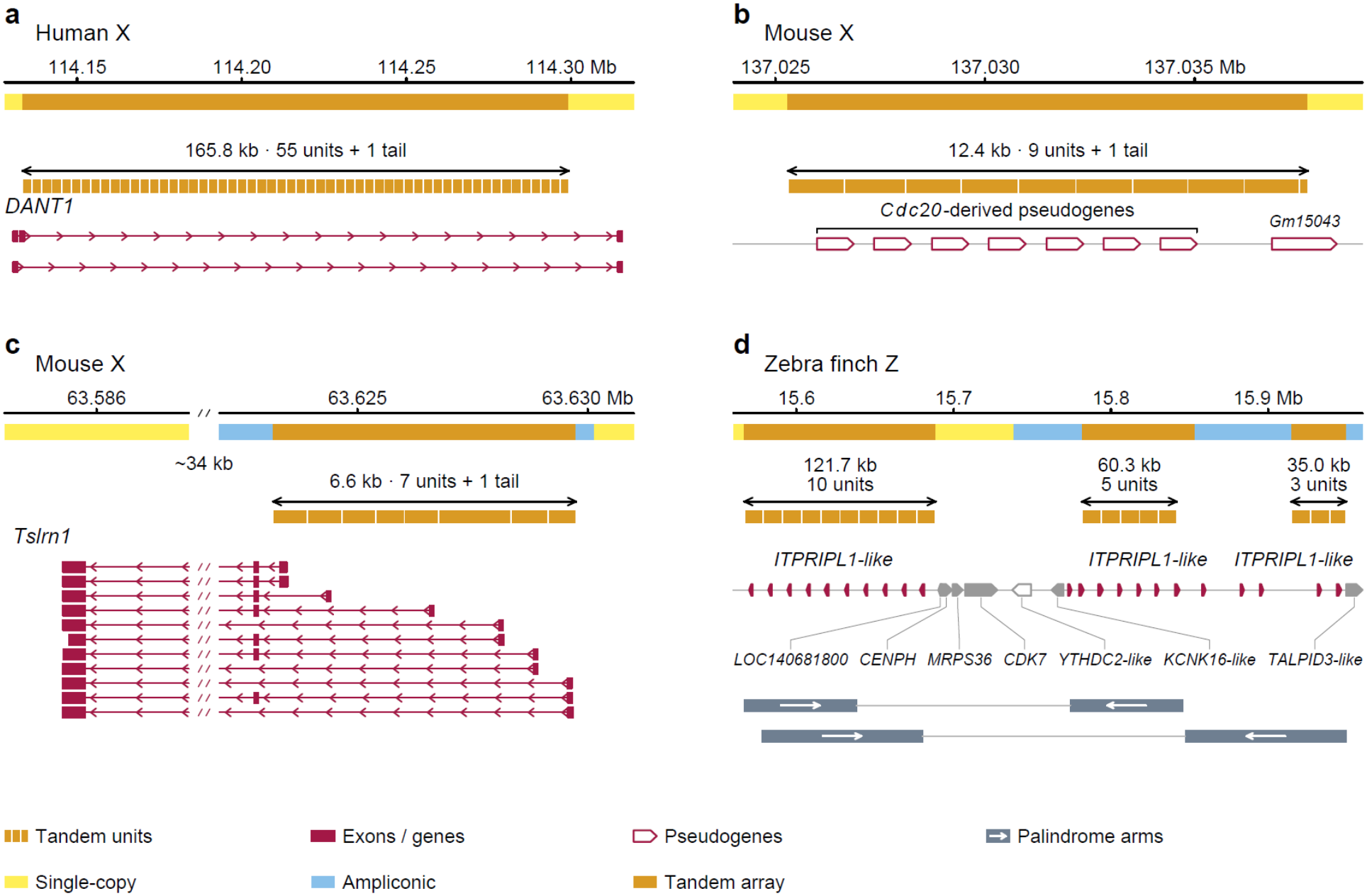
Genomic organization of gene-associated tandem arrays identified by AMPLICOVER. **a**, The *DXZ4* macrosatellite overlapping *DANT1* on human X. **b**, A tandem array containing *Cdc20*-derived processed pseudogenes on mouse X. **c**, A tandem array overlapping alternative first exons of *Tslrn1* on mouse X. Double slashes indicate an omitted ∼34 kb intronic interval; the two displayed segments use different genomic scales. **d**, Tandem arrays containing *ITPRIPL1*-like genes within a palindromic region on zebra finch Z. Gray bars with white arrows show two inverted-repeat pairs annotated by PALINDROVER, with arrows indicating orientation. Chromosome bands show sequence classes. Orange rectangles represent AMPLICOVER repeat units. Double-ended arrows indicate array spans, labeled with total length and unit count. Tails are terminal fragments within arrays, excluded from unit counts.

This arrangement links tandem repetition to alternative first-exon usage at a locus whose deletion reduces sperm counts without abolishing fertility (Wichman et al. 2017), although whether these alternative isoforms affect sperm production remains unknown. On zebra finch Z, three *ITPRIPL1*-like gene arrays containing ten, five, and three repeat units occurred within overlapping inverted-repeat arms (**Fig. 4d**). Duplication of this gene family has been reported previously (Antipov et al. 2026). Here, AMPLICOVER delineated three previously unannotated tandem arrays at a locus distinct from those previously reported. The same arm in the ten-unit array paired with an arm in the five-unit array and another arm in the three-unit array to form two overlapping palindromes (**Fig. 4d**). AMPLICOVER additionally identified tandem arrays associated with *XAGE1* and *LOC101928863*/*MIR514A* on human X, an intronic array in mouse *Chm*, and a tandem array associated with the mouse *Usp9x* locus (**Fig. S9**).

Across the six chromosomes with palindromic arrays, AMPLICOVER identified 12 palindromic arrays containing 374 annotated arms, ranging from four to 129 arms per array. The cattle and mouse Y arrays contained 127 and 129 arms, respectively, whereas individual arrays on cattle X, mouse X, human Y, and zebra finch Z contained four to 38 arms. Extensive palindromic arrays on ruminant Yq have previously been reported (Chang et al. 2013; Hughes et al. 2020; Ko et al. 2026). AMPLICOVER also identified an extensive palindromic array on mouse Yq, although its repeat organization was less regular than in cattle. This pattern is consistent with the previously described mixture of palindromes and tandem repeats on mouse Yq (Soh et al. 2014). However, AMPLICOVER did not identify tandem arrays corresponding to the large repeat units described in that study. Their composite organization may generate multiple *k*-mer distance baselines, disrupting the continuous periodic signal required for tandem-array detection (**Fig. S10**).

We found several instances in which palindromic arrays contained genes, suggesting that palindromic arrays are involved in ampliconic gene family expansions. On mouse X, seven arms of the proximal palindromic array carried a repeated cassette containing *Spin2* and *Btbd35* family genes in the same relative order and orientation (**Fig. 5a**). On zebra finch Z, the palindromic array contained two smaller tandem arrays and *PAK3*-like gene annotations on three of its eight arms (**Fig. 5b**). Thus, AMPLICOVER resolves palindromic arrays and their arms, which are difficult to identify with alignment-based methods but are biologically important.

**Figure 5.**
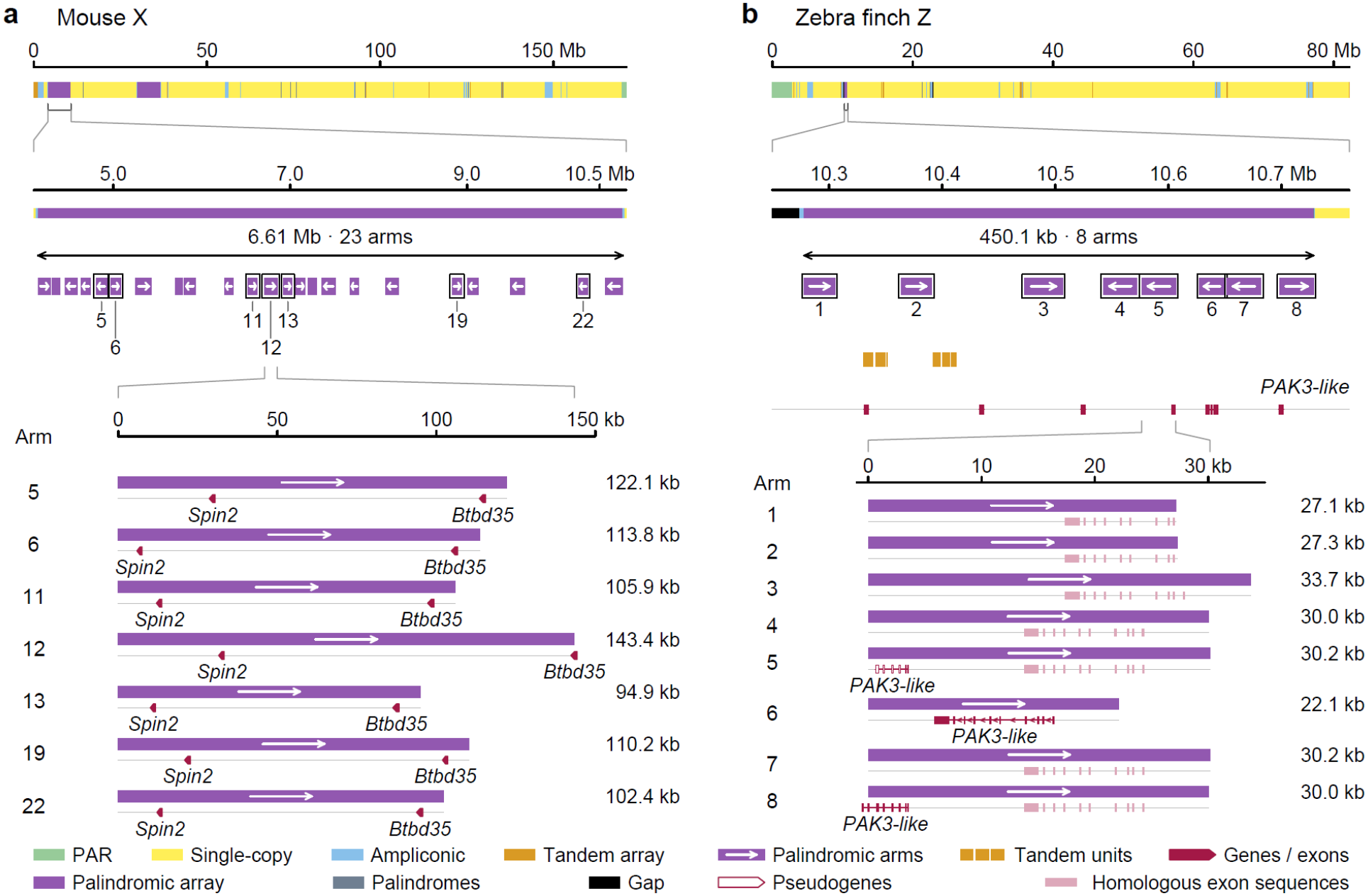
Gene organization within palindromic arrays identified by AMPLICOVER. **a**, Repeated gene cassettes in the mouse X palindromic array. Seven homologous arms carry *Spin2* and *Btbd35* family genes in the same relative order and orientation. **b**, *PAK3*-like genes and pseudogenes in the zebra finch Z palindromic array. Three arms overlap two protein-coding genes and one pseudogene from the *PAK3*-like family. Each panel shows chromosome-wide sequence classes (top), the selected palindromic array (middle), and gene arrangements in the outlined, numbered arms (bottom). White arrows indicate arm orientations. Amber bars indicate tandem repeat units; filled and open burgundy arrows indicate protein-coding genes and pseudogenes, respectively. Light burgundy blocks indicate homologous exon sequences identified by mapping the ten exons of *LOC140681837* in arm 6 to the other seven arms using BLASTN (identity ≥95%).

### Conclusions

AMPLICOVER uses *k*-mer profiles to automate previously separate analyses for identifying PAR boundaries and classifying sequences across sex chromosomes. It outperformed other *de novo* tandem repeat detection tools in identifying sex-linked gene arrays with widely varying repeat unit lengths at benchmark loci. AMPLICOVER also resolves individual palindrome arms within palindromic arrays that are difficult to characterize using alignment-only-based methods. Its unit-level resolution of centromeric satellites and its sensitivity to highly diverged ancient duplications remain limited. Using this approach, we identified previously uncharacterized arrangements of multicopy genes, pseudogenes, and noncoding transcripts within tandem and palindromic arrays on several mammalian and two avian sex chromosomes. As more T2T assemblies become available, AMPLICOVER will enable systematic comparisons of repeat architecture and multicopy gene evolution on sex chromosomes across species.

## METHODS

### *K*-mer counting and basic properties

AMPLICOVER comprises modules for sequence-class annotation (Sequence Class), tandem-array identification (Tandem Array), and palindromic-array identification (Palindromic Array). *K*-mers are counted with Meryl 1.0 (Rhie et al. 2020) on each chromosome and mapped to unmasked chromosome sequences with `meryl-lookup`, using *k* = 21 to limit coincidental *k*-mer sharing in mammalian genomes (e.g., ∼3 Gb), unless otherwise specified. Sequence class delineation combines *k*-mer sharing between partner sex chromosomes (X vs. Y or Z vs. W) with within-chromosome *k*-mer multiplicity, using canonical *k*-mers that treat a *k*-mer and its reverse complement as equivalent. Tandem-array detection indexes the positions of identical *k*-mer sequences. Palindromic-array detection uses distances between occurrences of the same canonical *k*-mer.

### Sequence-class annotation

Sequence Class module uses shared *k*-mers, present in both partner sex chromosomes (i.e., X and Y, or Z and W), and single-copy *k*-mers, occurring once within the chromosome being annotated. By default, AMPLICOVER classifies windows with a shared *k*-mer fraction ≥0.70 to identify PAR/Homologous regions (but this threshold can be modified by the user). Among the other windows, those with a single-copy *k*-mer fraction <0.25 (again, this fraction can be modified by the user) are classified as ampliconic, and the rest as single-copy.

With the `-e` option, AMPLICOVER automatically fits two linear boundaries to classify sequence in the two-dimensional space defined by the shared *k*-mer fraction and the square root of the single-copy *k*-mer fraction (several *k*-mer sizes were evaluated; **Fig. S11**). One boundary separates PAR/Homologous candidates from other sequence (solid line) using Gaussian mixture model (GMM) component selection and a minimum-density criterion, and the other separates single-copy from ampliconic sequence (dashed line) at the midpoint between parallel lines fitted to the single-copy and ampliconic core windows. Each fraction is calculated within windows of *W k*-mer start positions (default *W* = 10,000), sliding by one base across the target chromosome. Windows containing any *k*-mer with ambiguous bases, such as “N”, are excluded. Valid windows sampled at intervals of *W* bases are fitted with a ten-component bivariate GMM with full covariance matrices and 20 initializations.

PAR/Homologous candidates are selected from the two GMM components with the highest mean shared *k*-mer fractions. Each is selected if its mean is at least 0.7. If neither reaches 0.7, selection requires a Minimap2 (Li 2018) alignment between the partner chromosomes spanning at least 10 kb on each chromosome with at least 98% gap-compressed identity. When such an alignment is present, the component with the highest mean is selected. The second component is also selected if its mean is within 0.05 of the highest mean. If neither component reaches 0.7 and no qualifying alignment is found, no PAR/Homologous component is selected.

When PAR/Homologous candidates are present, a straight line (curved on the original scale; **Fig. S11**) separates them from the other components. AMPLICOVER fits the line with the PAR/Homologous candidate component means on one side and the remaining component means on the other. All points with a shared *k*-mer fraction of 1.0 are kept on the PAR/Homologous side because every valid *k*-mer is present in the partner chromosome, regardless of within-chromosome copy number. To find the minimum-density line, AMPLICOVER calculates the perpendicular distances of window points from each candidate line and estimates the density using a Gaussian kernel. AMPLICOVER selects the line with the lowest estimated density.

Among the remaining GMM components, those with the highest and lowest mean square root of the single-copy *k*-mer fraction define the single-copy and ampliconic cores, respectively. AMPLICOVER fits a line to the single-copy-core windows using ordinary least squares, obtaining slope *m* and single-copy intercept *b*_SC_. Keeping this slope fixed, it estimates the ampliconic intercept as

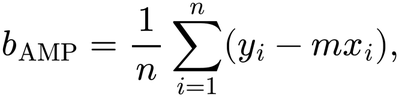

where *n* is the number of ampliconic-core windows, *xᵢ* is the shared *k*-mer fraction, and *yᵢ* is the square root of the single-copy *k*-mer fraction. The line midway between the two parallel lines separates single-copy from ampliconic sequence:

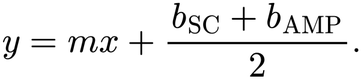

Among windows outside the PAR/Homologous group, those below the midpoint line are ampliconic, and those on or above it are single-copy.

The fitted rules are applied to the sliding-window tracks to produce contiguous segments. Boundaries are refined within 10 kb of each provisional transition using Dynp in ruptures (Truong et al. 2020), with a continuous piecewise-linear cost, two change points and a 25-bp search grid. The later change point is refined to a local signal extremum at base resolution. Transitions involving ampliconic sequence use the single-copy-fraction track; other PAR/Homologous transitions use the shared-fraction track.

Minimap2 alignments (Li 2018) are then combined with the provisional PAR/Homologous segments to identify PAR/Homologous regions. Alignments use the `asm10` preset with secondary alignments disabled. Records spanning at least 10 kb on both chromosomes are retained for classification from their aggregate, unsmoothed *k*-mer fractions. At this stage, alignment intervals belonging to the PAR/Homologous group are identified using their shared and single-copy *k*-mer fractions and the previously fitted classification rules. PAR/Homologous alignment intervals and segments separated by at most 100 kb are joined, and chains spanning less than 100 kb are discarded. When a *k*-mer-defined PAR/Homologous segment extends beyond an alignment, the additional sequence is included only if it is also classified as PAR/Homologous.

To distinguish PAR from Homologous regions, shared *k*-mer fractions are recalculated in nonoverlapping windows of 5,000 *k*-mer start positions. For each region, a one-dimensional GMM is fitted to the shared *k*-mer fractions of windows classified as PAR/Homologous, selecting one to six components by the Bayesian information criterion. The region with the highest mean shared fraction is designated the PAR reference. Additional regions are assigned to PAR when the area shared by their fitted probability-density curve and the reference curve exceeds 0.05, and the remaining regions are designated Non-PAR homologous.

### Tandem array analysis

Identical *k*-mer occurrences are sorted by genomic position. For each position, we calculate distances to the nearest preceding and following occurrence of the same *k*-mer and the minimum available distance. Distances for missing directional matches and single-copy *k*-mers are recorded as zero. Tandem arrays are identified from locally concentrated distance distributions and their consistency between neighboring windows.

Within windows of size *W* (default = 1,000 bp), the diversity of minimum *k*-mer distances is calculated as the exponential of Shannon entropy (*D*_eff_ = exp(*H*)). Each single-copy *k*-mer is treated as a unique item when calculating Shannon entropy. Similarity between adjacent, nonoverlapping windows of size *W* is calculated using a Gaussian-kernel soft-Jaccard measure. Let *a* and *b* contain the counts of positive distance values in the two windows, and let *u_A_* and *u_B_* be the numbers of single-copy *k*-mers. Kernel weights (*K*) between distance values are Gaussian, with a default standard deviation (SD) of 1,000 bp and weights set to zero outside ±4 SD to reduce computation while retaining approximately 99.994% of the Gaussian kernel’s total mass. The kernel weights and Jaccard similarity *J*_soft_ are calculated as:

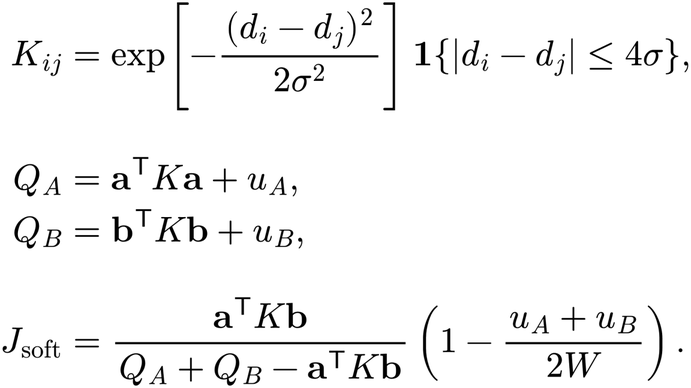

where *d_i_* and *d_j_* are distance values, σ is the Gaussian standard deviation, 1{·} is the indicator function, and *W* is the window size. The final factor in *J*_soft_ penalizes windows containing single-copy *k*-mers. We compute similarities separately for preceding, following, and minimum-distance tracks at 1 bp resolution. As the windows shift by 1 bp, the matrix products are updated incrementally using the contributions of positions entering and leaving each window, avoiding a full pairwise calculation at every position. Minimum-distance similarity is used for array detection and extension. The maximum of the preceding- and following-distance similarities is used to separate adjacent arrays that together form a palindrome, splitting candidates where this value falls below 0.1.

Candidate arrays are initiated when effective diversity *D*_eff_ is ≤25 and soft-Jaccard similarity is ≥0.8 by default. Arrays are extended using relaxed thresholds of effective diversity ≤50 and similarity ≥0.5 by default. If the extension criteria are not met, extension stops when minimum-distance similarity declines persistently or falls to or below the termination threshold (default = 0.5). Boundaries are refined using nearby similarity minima. The representative repeat-unit length is the modal positive minimum distance after restricting distances to their interquartile range. Within each unit-length window, the proportion of canonical *k*-mers whose previous occurrence lies within the candidate array is calculated. The candidate is split where this proportion falls below the threshold (default = 0.1). Nearby fragments (gap ≤0.5 unit lengths) are merged when their *k*-mer connection ratio reaches a threshold (default = 0.5).

Repeat units are identified by aligning sequences from the beginning of each candidate array, with lengths equal to the estimated period and 1.2 times that period, back to the array using Minimap2 (Li 2018). Only forward-orientation matches are considered tandem units. The first refined repeat unit is then realigned to the terminal region of the array to recover missed terminal units and refine the final unit boundary. Alignment filtering uses a minimum aligned-length/query-length ratio of 0.7 and sequence identity of 0.6, with the effective query length adjusted at array ends. Nested hits are removed, and Edlib alignments (Šošić and Šikić 2017) correct repeat-unit boundaries at truncated alignment starts, gaps between units and array ends. Individual repeat-unit boundaries are identified only when the estimated repeat-unit length is at least 50 bp; arrays with shorter estimated periods can remain in the array catalogue without resolved units. Complete units (u1, u2…) and terminal partial units (ut) are recorded separately.

### Palindromic array analysis

Distances to preceding and following canonical *k*-mer matches are calculated and smoothed with a centered 1,001-bp median filter. Within an ideal inverted repeat, moving along an arm changes the distance to the matching opposite-arm position by twice the distance moved:

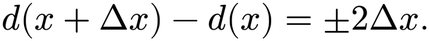

The sign indicates whether the distance increases or decreases along the arm in the scan direction. The algorithm tracks regions where distance changes approximately linearly with genomic position. It tests whether slopes between successive accepted positions differ from the expected slope by no more than a user-defined tolerance (default = 0.1). If this fails, it checks the slope from the track’s first position and the median distance change across a forward window (default = 100 positions). Tracks must meet a minimum span (default = 5 kb) and a minimum ratio of accepted positions to track length in bases (default = 0.3).

Palindromes whose arms retain sequence homology but diverged long ago may not be detected by the distance-based algorithm. AMPLICOVER aligns each candidate track to itself with Minimap2 (Li 2018) to identify these palindromes. Reverse-orientation alignments crossing the self-alignment diagonal refine arm boundaries, separating retained and clipped segments. Each clipped portion is then tested for merging with a neighboring track in the same scanning direction based on slope consistency. Redundant arm predictions are removed based on genomic overlap. Short arm fragments are filtered using a length cutoff that minimizes variation within the short- and long-arm groups (Otsu’s method (Otsu 1979)), unless the user specifies a minimum length.

To recover arm copies missed by *k*-mer distance detection, an alignment-based approach maps the retained arm sequences back to the candidate region with Minimap2 (Li 2018) using the `asm20` preset and `--secondary=yes`. Matches require at least 80% gap-compressed identity and a user-defined minimum query coverage (default = 80%). To limit the number of mapped arms selected, arm copy number for a focal region is estimated using canonical *k*-mers (default *k* = 21) that are not repeated within any retained arm. To estimate arm copy number, a histogram is constructed using only the selected *k*-mers from retained arms, with their multiplicities counted across the focal region. The histogram of these copy counts is smoothed across three bins, and peaks are identified beyond the first valley in the low-copy region. Then, arm copy number is estimated from the selected peak’s position on the *k*-mer multiplicity axis. First, peaks must have a prominence, measured as their height above the higher of the two flanking minima, of at least 10% of the maximum smoothed count in the search range by default. Second, preference is given to peaks where the selected *k*-mers constitute at least 55% of all distinct *k*-mers in the three-bin window centered on the peak. Third, the qualifying peak with the highest multiplicity is selected as the arm copy-number estimate. If no peak meets the 55% criterion, the highest-multiplicity peak meeting the prominence threshold is selected instead.

Using this copy-number estimate as an upper limit on the number of arms selected, dynamic programming selects nonoverlapping mapped arm intervals that maximize the total number of matched bases. Candidate intervals are sorted by genomic end position, and the optimal combination is calculated as follows:

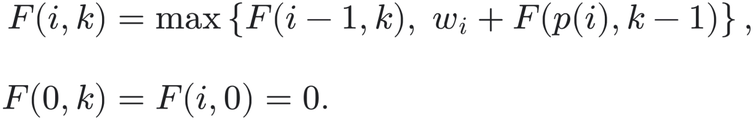

where *F*(*i*,*k*) is the maximum matched-base total obtained using at most *k* placements among the first *i* candidates, *w_i_* is the number of matched bases in candidate *i*, and *p*(*i*) is the last preceding candidate ending at or before candidate *i* begins. Backtracking at the estimated copy-number limit produces the selected arm coordinates.

As an optional downstream module for additional comparison of arm structure, AMPLICOVER also provides structural distances and clustering of the selected arms. SibeliaZ (Minkin and Medvedev 2020) aligns homologous sequences using a default *k* of 15 and an abundance filter of 150, followed by maf2synteny with a default block-size setting of 500 bp. Each arm is represented by the order and orientation of its homologous blocks. Structural distance between two arms is calculated as the smaller Levenshtein distance between the forward and reverse-complement comparisons, divided by the larger number of blocks in the two arms. HDBSCAN (Campello et al. 2013) groups structurally similar arms using a minimum cluster size of 2 and a cluster-selection epsilon of 0.25. Within each cluster, arm block sequences are oriented relative to the arm containing the most blocks.

Prior to running this module, to define candidate regions of the palindromic array, we merged ampliconic intervals within 30 kb and subtracted tandem arrays ≥500 kb. We kept regions ≥300 kb long with less than 50% tandem-array coverage and identified palindromic array arms in each separately. Alignments of arm sequences back to each region required ≥50% query coverage.

### Genome assemblies and annotations

We analyzed cattle, human, and mouse X/Y chromosomes and zebra finch Z/W chromosomes from T2T assemblies. Cattle assemblies and gene and repeat annotations were obtained from (Ko et al. 2026). Public assemblies comprised human (GCF_009914755.1, combining CHM13 X and HG002 Y), mouse (GCA_056825265.1), and zebra finch (GCF_048771995.1) sex chromosomes. Gene annotations were downloaded from NCBI RefSeq for human and zebra finch, and obtained from the assembly studies (Liu et al. 2024; Li et al. 2026) for mouse. Repeat annotations were obtained from (Makova et al. 2024) for human and from the respective assembly studies for mouse and zebra finch (**Table S2**).

### AMPLICOVER analysis

We ran AMPLICOVER v0.6.3-alpha to annotate sequence classes on each chromosome and detect tandem and palindromic arrays chromosome-wide.

### Sequence-class evaluation

Total lengths of each sequence class on the human X and Y chromosomes annotated by AMPLICOVER were compared with those reported in (Makova et al. 2024). This comparison used raw AMPLICOVER class calls, with tandem array spans intersected with the ampliconic class. The published X-transposed and ancestral categories were compared with AMPLICOVER Homologous and Single-copy calls, respectively.

PAR boundaries were compared with the published human (Makova et al. 2024) and cattle annotations (Ko et al. 2026). For mouse and zebra finch, we estimated reference PAR boundaries independently from sex-chromosome alignments and PacBio HiFi read depth for each species. We mapped HiFi reads using Minimap2 (Li 2018) (`map-hifi`) to references containing the autosomes and each sex chromosome separately. We manually defined PAR boundaries where high X-Y or Z-W sequence similarity dropped, diploid read depth halved, and heterozygous variants disappeared (Ko et al. 2026).

### Tandem-array benchmarking

We compared AMPLICOVER with TRASH2 (Wlodzimierz et al. 2023) and AniAnn’s (Sweeten et al. 2026) using nine curated gene-array loci: cattle Y *TSPY1*, *TSPY3* and *RBMY*, human X *GAGE*, *CT47A* and *CT45A*, human Y *TSPY*, mouse X *H2al1*, and the zebra finch Z *ITPRIPL1*-like locus. Benchmark loci were selected from gene families reported in the literature to form tandem arrays, requiring at least five annotated protein-coding copies per locus in the corresponding genome annotation (**Table S3**). For cattle *TSPY3*, which had multiple qualifying loci, the longest locus was selected. Initial boundaries were the minimum gene start and maximum gene end among the selected members, including pseudogenes. Three additional well-known gene-array loci, cattle *PRAMEY*, mouse *Rhox2*, and mouse *Rbmy*, showed changes in repeat orientation or interruptions in the tandem repeat signal and were therefore excluded from the primary benchmark and evaluated separately (**Fig. S5**).

For each locus, we extracted the sequence from the first selected gene start to the last selected gene end, with 500-kb flanks on both sides, stopping at chromosome ends where necessary (*RBMY*). AMPLICOVER used default tandem-array settings and a *k*-mer database generated separately for each input sequence. TRASH2 (commit 735bb6e) was run with maximum unit sizes of 1 kb (default), 10 kb, 25 kb, and 50 kb. AniAnn’s 0.7.1.post2 was run with central window sizes of 2 kb (default), 10 kb, 25 kb, and 50 kb. This parameter sets the sequence-window size used to calculate similarity.

We refined the reference array boundaries using LASTZ (Harris 2007) to evaluate the accuracy of array boundaries predicted by each tool. We aligned the sequence from the first gene start to the last gene end against the same locus with 500-kb flanks on both sides to identify repeat sequence extending beyond the annotated genes. We excluded genes at either end whose lengths differed by more than 50% from the median length of the other genes when defining the LASTZ (Harris 2007) query. We retained same-orientation alignments with at least 90% identity, including self-alignments. We merged these intervals and selected the merged interval with the greatest overlap with the query span as the final benchmark region. The benchmark unit size was the median start-to-start distance between adjacent protein-coding genes in the original annotation.

For each locus and tool setting, we evaluated the predicted array with the highest minimum reciprocal overlap, calculated as the overlap length divided by the longer of the benchmark interval and the predicted array interval. Whether an array was detected was determined by an overlap score of at least 0.5. We considered a tool’s unit-size estimate reliable if it was within 5% of the benchmark unit size. We compared AMPLICOVER’s modal unit size, TRASH2’s median repeat width, and AniAnn’s estimated unit size.

### Palindrome comparison

Palindromes within cattle, mouse, and zebra finch sex chromosomes were identified using PALINDROVER from LASTZ (Harris 2007) self-alignments of each chromosome, with a minimum arm length of 8 kb, minimum identity of 98%, and maximum spacer length of 500 kb. Satellite, low-complexity, and simple-repeat annotations were used as a blacklist, excluding palindromes when these annotations covered at least 80% of either arm. We used existing human palindrome annotations from (Makova et al. 2024). We compared these annotations with AMPLICOVER’s palindromic arrays.

### Integration of sequence-class annotations

Final chromosome annotations combined PAR, Homologous, Palindromic array, Tandem array, Palindromes, Other ampliconic, and Single-copy classes. PAR had priority over the other sequence classes. We retained homologous intervals after subtracting PAR and palindrome arms. We retained palindromic arrays with at least four remapped arms covering at least 30% of the original candidate-region length. Palindromic array spans extended from the first arm start to the last arm end, including intervening sequence. Within palindromic arrays, tandem arrays containing at least ten units were assigned to the Tandem array class. We manually included the adjacent three-unit *PRAMEY* array on cattle Y in the Tandem array class. Other tandem arrays with fewer than ten units within palindromic arrays were classified as part of the Palindromic array regions. Palindrome arms outside the classes assigned above were classified as Palindromes. Ampliconic sequences outside these classes were classified as Other ampliconic. All other non-gap positions were classified as Single-copy. Thus, class lengths were mutually exclusive.

### Identification of gene arrays

To identify tandem gene arrays, we first grouped genes within each candidate array into families based on sequence similarity. For protein-coding genes, we compared the amino acid sequences encoded by the longest-CDS transcript of each gene using BLASTP (Camacho et al. 2009). For lncRNAs, we compared the nucleotide sequences of the longest spliced transcript of each gene using BLASTN (Camacho et al. 2009). We defined families separately for protein-coding genes and lncRNAs using reciprocal hits with at least 50% identity, at least 50% query coverage, and E-values ≤0.001 in both directions. Next, we identified a tandem gene array when genes from the same family occurred in at least two repeat units and in at least half of the units in the array. We counted a gene in an array or repeat unit if its genomic midpoint fell within that interval. Each gene was counted once regardless of the number of transcript isoforms.

### Code availability of AMPLICOVER

AMPLICOVER is available at https://github.com/makovalab-psu/amplicover

## ACKNOWLEDGMENTS

We thank Adam M. Phillippy for reviewing the manuscript. This work was supported by a grant R03HG014804 and the Willaman Chair Endowment Fund to KDM. Computational resources were provided by the ACES cluster at Texas A&M High Performance Research Computing (NSF award 2112356), the Roar Core Facility at The Pennsylvania State University’s Institute for Computational and Data Sciences (RRID:SCR_026424), and Expanse at the San Diego Supercomputer Center, University of California San Diego (NSF award 1928224). Access to ACES and Expanse was provided through allocation AGR260010 from the Advanced Cyberinfrastructure Coordination Ecosystem: Services & Support (ACCESS) program (Boerner et al. 2023), supported by NSF grants 2138259, 2138286, 2138307, 2137603, and 2138296.

## Notes

### Competing Interest Statement

The authors have declared no competing interest.

