## Supplementary Information for "AMPLICOVER: *k*-mer-based annotation of sequence classes and tandem and palindromic arrays on sex chromosomes"

### SUPPLEMENTARY MATERIAL


**SUPPLEMENTARY MATERIAL** **1**

**SUPPLEMENTARY FIGURES** **2**

- Fig. S1. Sequence-class composition of eight sex chromosomes based on AMPLICOVER annotations 2
- Fig. S2. Human Y palindromic array identified by AMPLICOVER 3
- Fig. S3. Mouse Y pseudoautosomal region and X-Y sequence alignment 4
- Fig. S4. Zebra finch Z pseudoautosomal region and Z-W sequence alignment 6
- Fig. S5. Tandem array detection at loci with complex repeat structures 8
- Fig. S6 Comparison of tandem array detection on the human Y chromosome 10
- Fig. S7. Tandem repeat annotation of the cattle Y centromere 12
- Fig. S8. Palindromic arrays on the mouse X and Y chromosomes 13
- Fig. S9 Tandem arrays at selected gene loci on the human and mouse X chromosomes 14
- Fig. S10 Palindrome arms and k-mer distance signal within the mouse Yq palindromic array. 16
- Fig. S11. Effect of k-mer length on the separation of sequence classes on the cattle and human Y chromosomes 17

**SUPPLEMENTARY NOTES** **18**

- Note S1. Discrepancies between single-copy and ampliconic sequence annotations on the human Y chromosome 18

**REFERENCES** **19**

### SUPPLEMENTARY FIGURES

#### Fig. S1. Sequence-class composition of eight sex chromosomes based on AMPLICOVER annotations

**a,** Total length occupied by each sequence class. AMPLICOVER-annotated pseudoautosomal regions (PARs), single-copy regions, ampliconic regions, and non-PAR homologous regions. Tandem and palindromic arrays were called independently. Palindromes outside arrays (labeled Palindromes) were annotated using PALINDROVER (Makova et al. 2024), except for human chromosomes, for which published palindrome annotations were used (Makova et al. 2024). These annotations were combined, and overlaps were resolved to produce mutually exclusive classes (see Methods). Other ampliconic regions are ampliconic regions outside tandem arrays, palindromic arrays, and palindromes. **b**, Comparison of sequence-class proportions on the human X and Y chromosomes between published annotations (Makova et al. 2024) and AMPLICOVER.

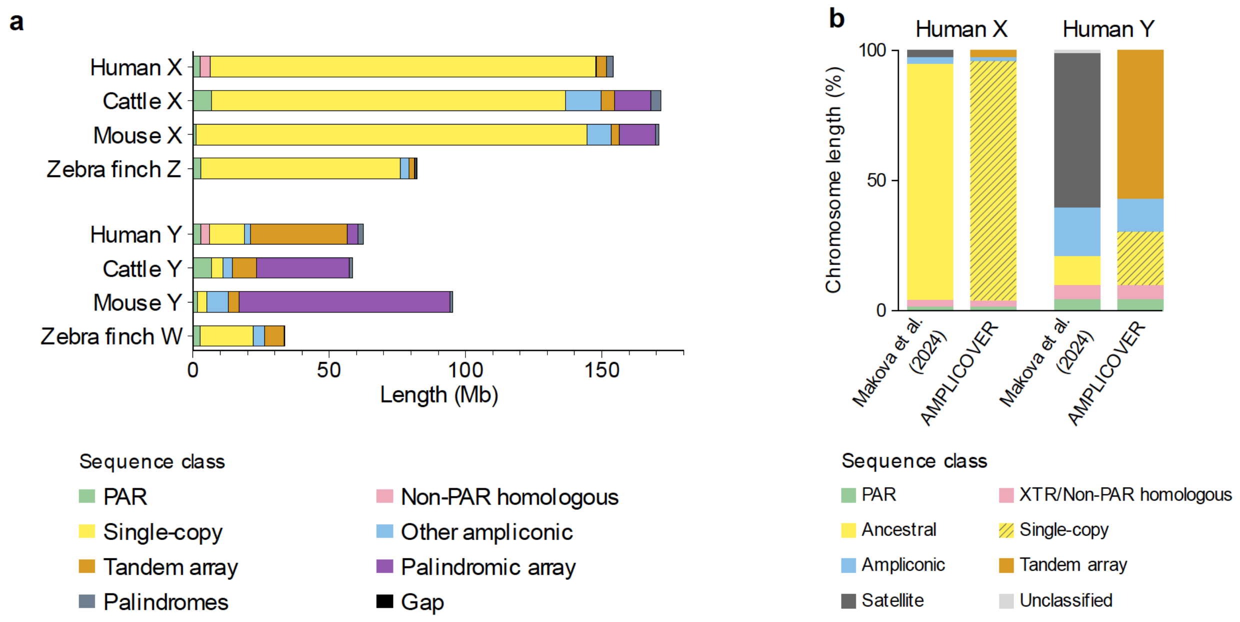

**Fig. S2. Human Y palindromic array identified by AMPLICOVER**

Genomic overview of the human Y palindromic array and surrounding regions, showing distances to the next and previous occurrences of identical canonical k-mers, AMPLICOVER sequence classes and mapped arms, published palindrome annotations (Makova et al. 2024), and gene annotations. Published palindrome arms shorter than 50 kb are omitted. Arrows indicate relative arm orientations. The detected array includes arm sequences corresponding to Q7.7 and Q8, and their additional mapped copies.

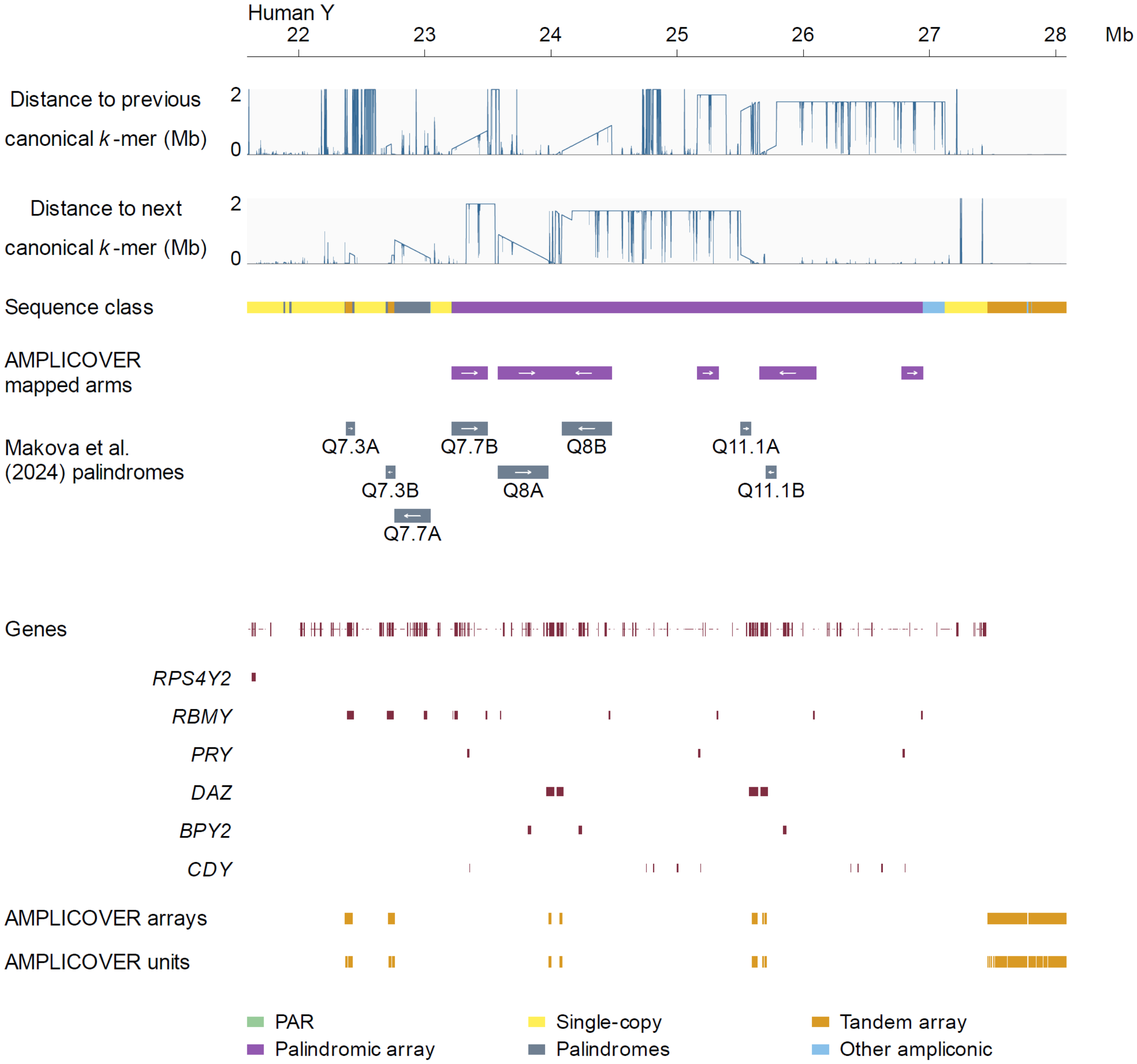

### Fig. S3. Mouse Y pseudoautosomal region and X-Y sequence alignment

Genomic view of the mouse Y pseudoautosomal region (PAR) and its alignment to the corresponding region of the X chromosome. **a**, Overview of the mouse Y PAR. Tracks show PacBio HiFi read depth, AMPLICOVER sequence classes, and X-Y LASTZ alignments with ≥98% identity. **b**, Enlarged view of the PAR boundary. Individual PacBio HiFi read alignments added. **c**, X-Y alignment dot plots. Whole-chromosome alignments (left) and the PAR vicinity (right) are colored by sequence identity.

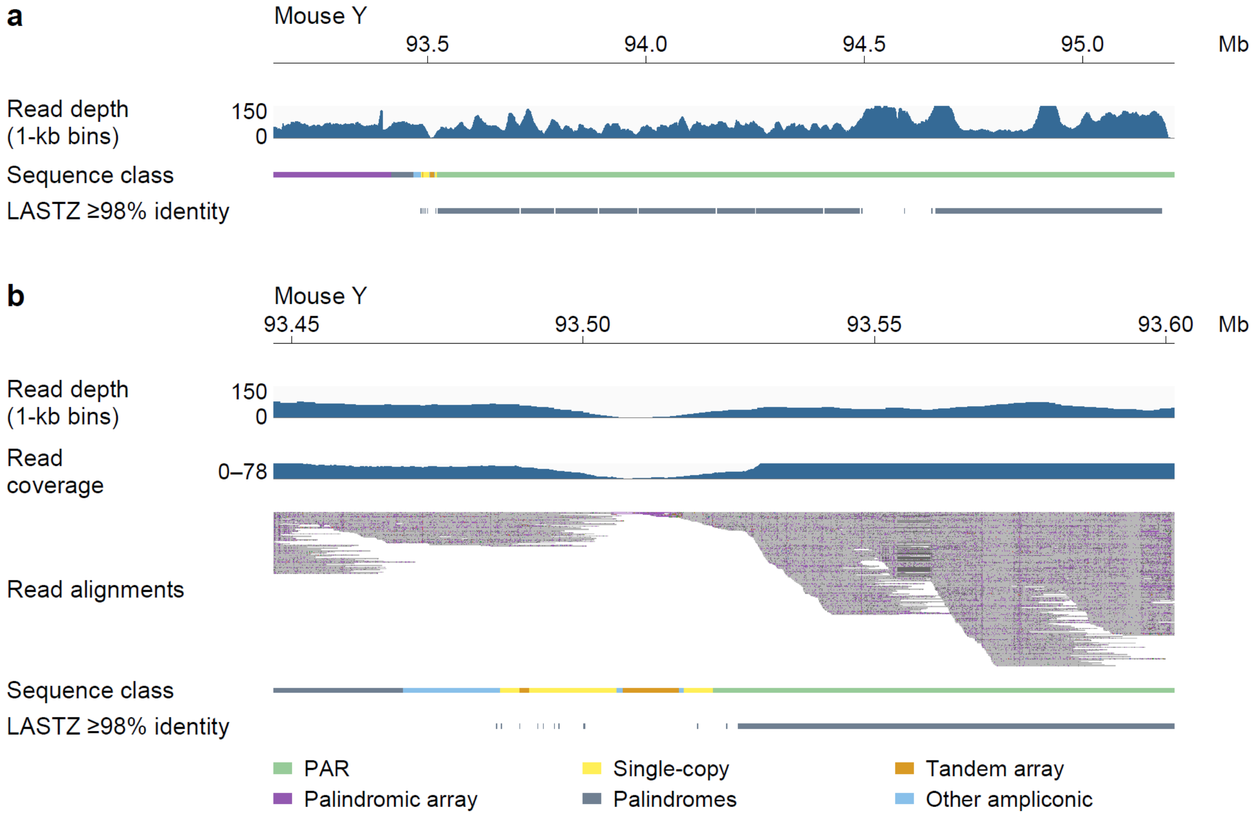

**c**

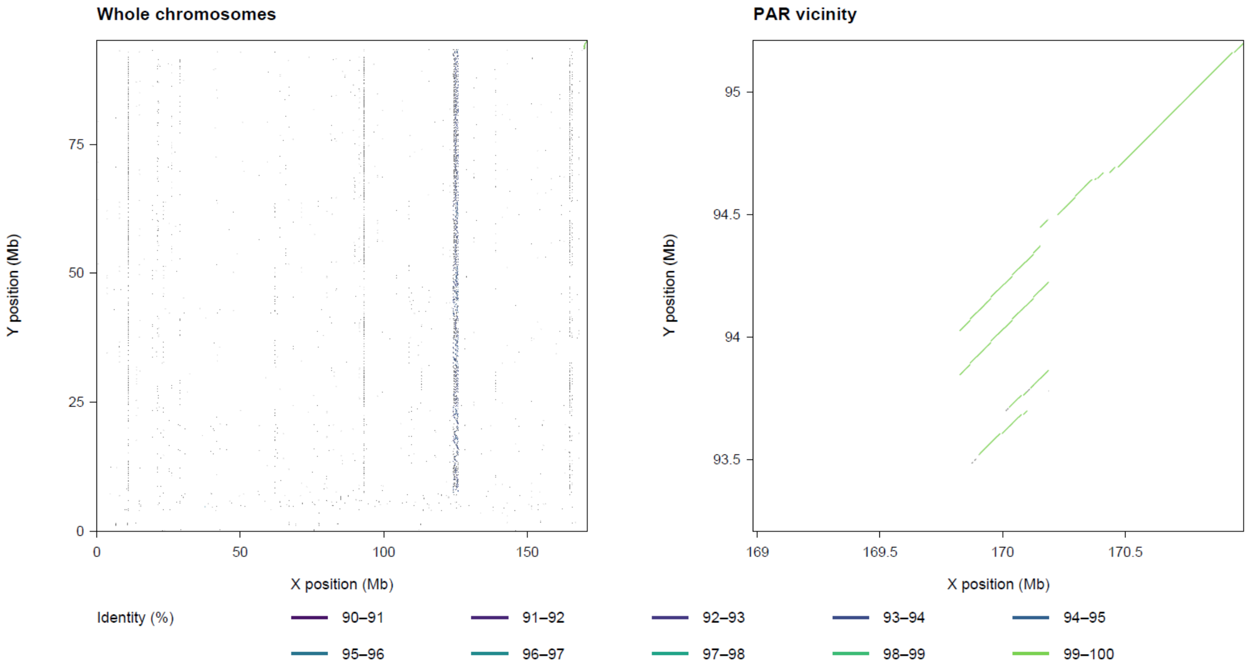

Whole chromosomes
Y position (Mb)
75
50
25
0
0
50
100
150
X position (Mb)
PAR vicinity
Y position (Mb)
95
94.5
94
93.5
169
169.5
170
170.5
X position (Mb)
Identity (%)
90–91
91–92
92–93
93–94
94–95
95–96
96–97
97–98
98–99
99–100

#### Fig. S4. Zebra finch Z pseudoautosomal region and Z-W sequence alignment

**a**, Overview of the zebra finch Z pseudoautosomal region (PAR). Tracks show PacBio HiFi read depth, *k*-mer multiplicity, AMPLICOVER sequence classes and Z-W LASTZ alignments, including separate tracks for ≥98% and 96–98% identity. **b**, Enlarged view of the PAR-flanking region. Tracks show read depth, *k*-mer multiplicity, individual read alignments, sequence classes and Z-W alignments. **c**, Z-W alignment dot plots. Whole-chromosome alignments (left) and the PAR vicinity (right) are colored by sequence identity. Marginal tracks indicate median tandem repeat unit lengths, with gray marking arrays without called units.

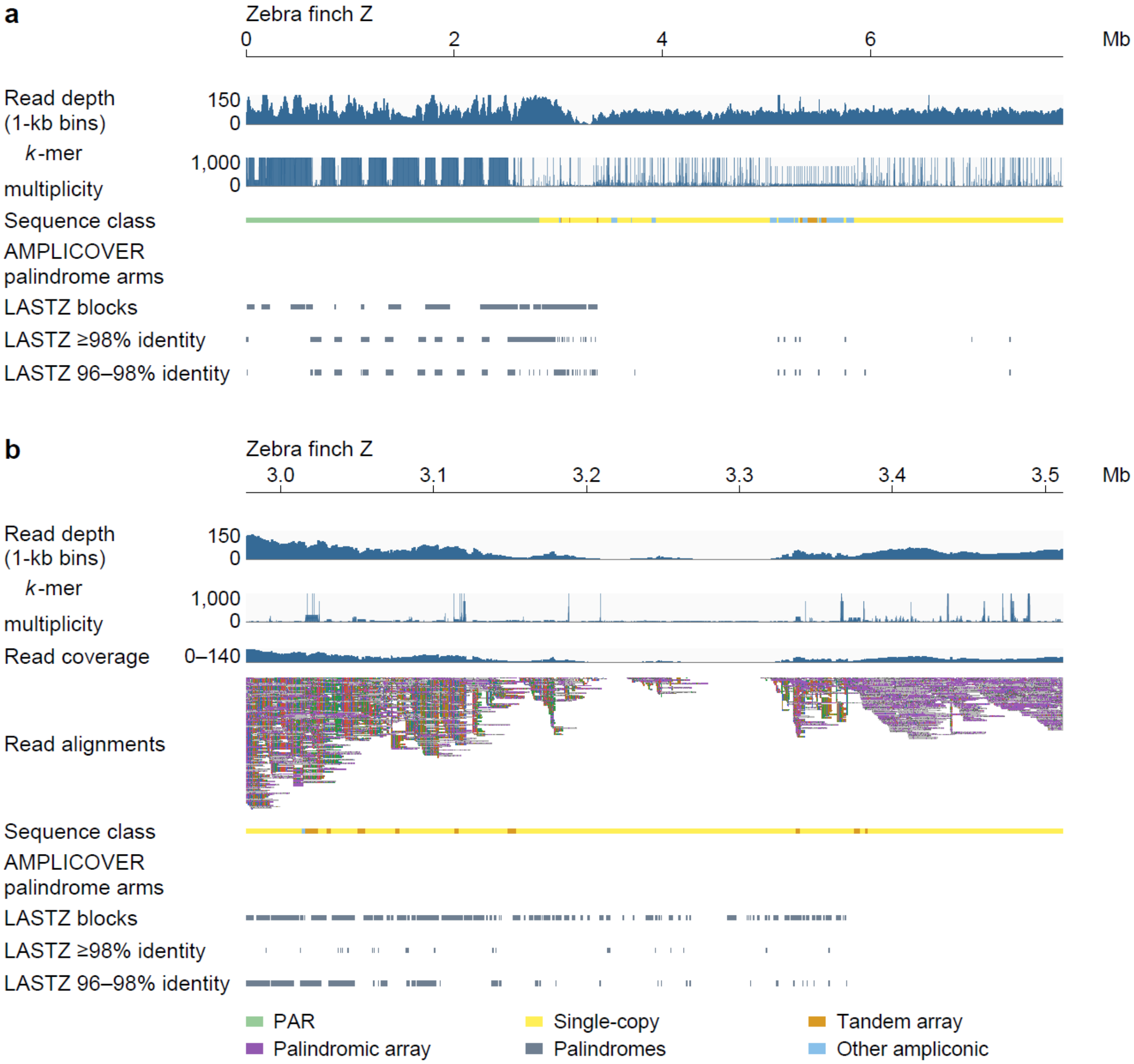

**c**

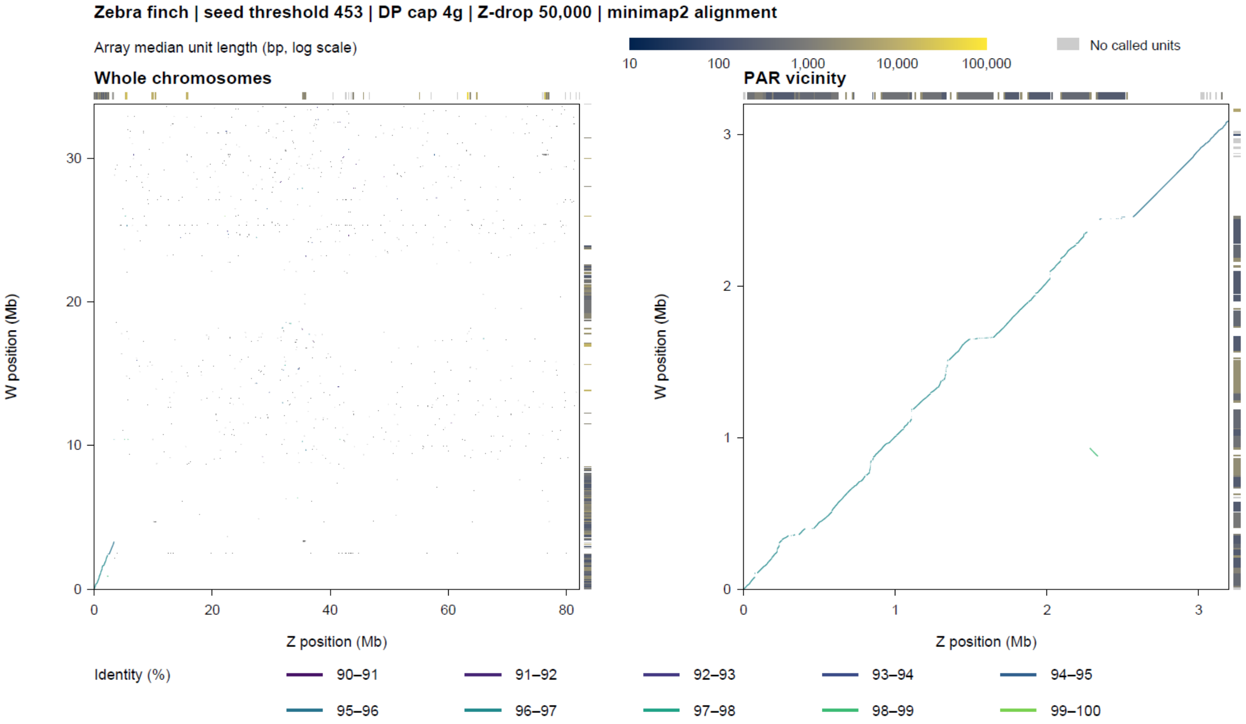

Zebra finch | seed threshold 453 | DP cap 4g | Z-drop 50,000 | minimap2 alignment
Array median unit length (bp, log scale)
10
100
1,000
10,000
100,000
No called units
Whole chromosomes
W position (Mb)
30
20
10
0
0
20
40
60
80
Z position (Mb)
PAR vicinity
W position (Mb)
3
2
1
0
0
1
2
3
Z position (Mb)
Identity (%)
90–91
91–92
92–93
93–94
94–95
95–96
96–97
97–98
98–99
99–100

**Fig. S5. Tandem array detection at loci with complex repeat structures**

At cattle *PRAMEY*, AMPLICOVER separated adjacent repeat blocks with opposite orientations, whereas AniAnn’s called one interval spanning both blocks. Performance at this locus therefore depends on whether an array is defined by direct repeats or includes inverted copies. TRASH2 detected no array at cattle *PRAMEY* under any tested maximum unit size, whereas AMPLICOVER recovered the expected 21.3-kb repeat unit. At mouse *Rbmy*, AMPLICOVER produced separate calls around a 7.3-kb insertion/deletion difference between repeat copies. Further downstream, repeated drops in the *k*-mer Jaccard signal fragmented candidate regions, preventing extension and subsequent recovery into a single array. AniAnn’s did not call this locus at any tested window size. TRASH2 spanned the interruption but identified 3-9 bp repeats rather than the approximately 32-kb gene-array units. At mouse *Rhox2*, AMPLICOVER called the upstream portion of the locus and stopped within a 4.6-kb span of disrupted k-mer signal, whereas AniAnn’s called a larger interval spanning the downstream repeats. The downstream signal was too noisy to call another array, preventing AMPLICOVER’s array-fragment recovery algorithm from joining the region into a single array. We therefore considered these three loci separately from the benchmark of simple tandem arrays, as their scores reflect differences in how callers represent complex repeat structures. **a**, Cattle Y *PRAMEY*. AMPLICOVER separated adjacent repeat blocks with opposite orientations, whereas AniAnn’s called one array spanning both blocks. **b**, Mouse Y *Rbmy*. AMPLICOVER produced separate array calls across sequence interruptions. Shading marks a 7.3-kb insertion/deletion difference between repeat copies. **c**, Mouse X *Rhox2*. AMPLICOVER called the upstream portion of the locus, whereas AniAnn’s called a larger interval spanning the downstream repeats. Shading marks a 4.6-kb span of disrupted *k*-mer signal near the AMPLICOVER array boundary. Sequence classes, *k*-mer signals, array and unit calls, LASTZ alignments and gene annotations are shown. Q indicates the LASTZ query interval used to refine the array boundaries.

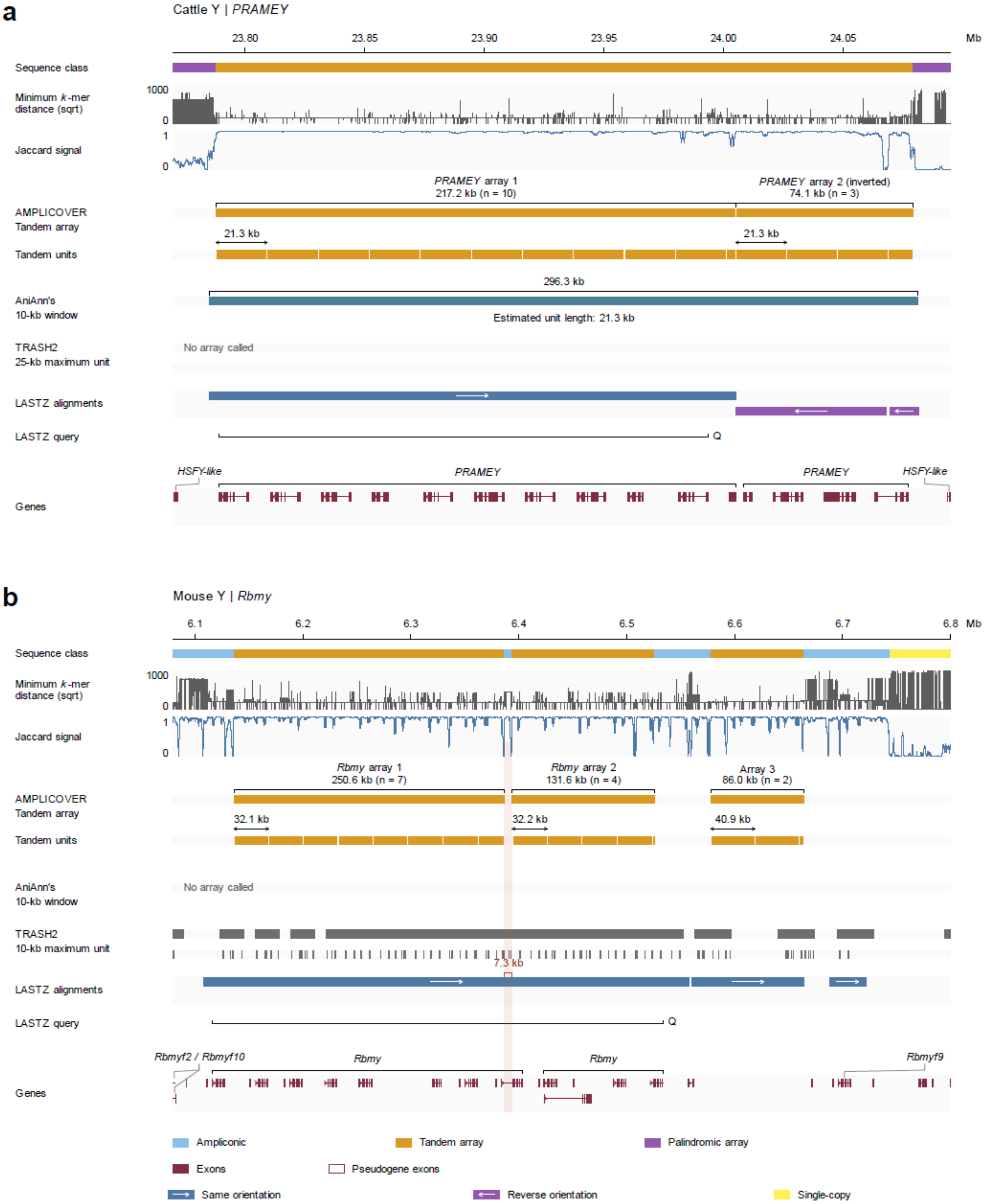

a
Cattle Y | *PRAMEY*
23.80
23.85
23.90
23.95
24.00
24.05
Mb
Sequence class
Minimum *k*-mer distance (sqrt)
1000
0
Jaccard signal
1
0
*PRAMEY* array 1
217.2 kb (n = 10)
*PRAMEY* array 2 (inverted)
74.1 kb (n = 3)
AMPLICOVER
Tandem array
21.3 kb
21.3 kb
Tandem units
296.3 kb
AniAnn's
10-kb window
Estimated unit length: 21.3 kb
TRASH2
25-kb maximum unit
No array called
LASTZ alignments
LASTZ query
Q
*HSFY-like*
*PRAMEY*
*PRAMEY*
*HSFY-like*
Genes
b
Mouse Y | *Rbmy*
6.1
6.2
6.3
6.4
6.5
6.6
6.7
6.8
Mb
Sequence class
Minimum *k*-mer distance (sqrt)
1000
0
Jaccard signal
1
0
*Rbmy* array 1
250.6 kb (n = 7)
*Rbmy* array 2
131.6 kb (n = 4)
Array 3
86.0 kb (n = 2)
AMPLICOVER
Tandem array
32.1 kb
32.2 kb
40.9 kb
Tandem units
AniAnn's
10-kb window
No array called
TRASH2
10-kb maximum unit
7.3 kb
LASTZ alignments
LASTZ query
Q
*Rbmyf2 / Rbmyf10*
*Rbmy*
*Rbmy*
*Rbmyf9*
Genes
Ampliconic
Tandem array
Palindromic array
Exons
Pseudogene exons
Same orientation
Reverse orientation
Single-copy

**c**

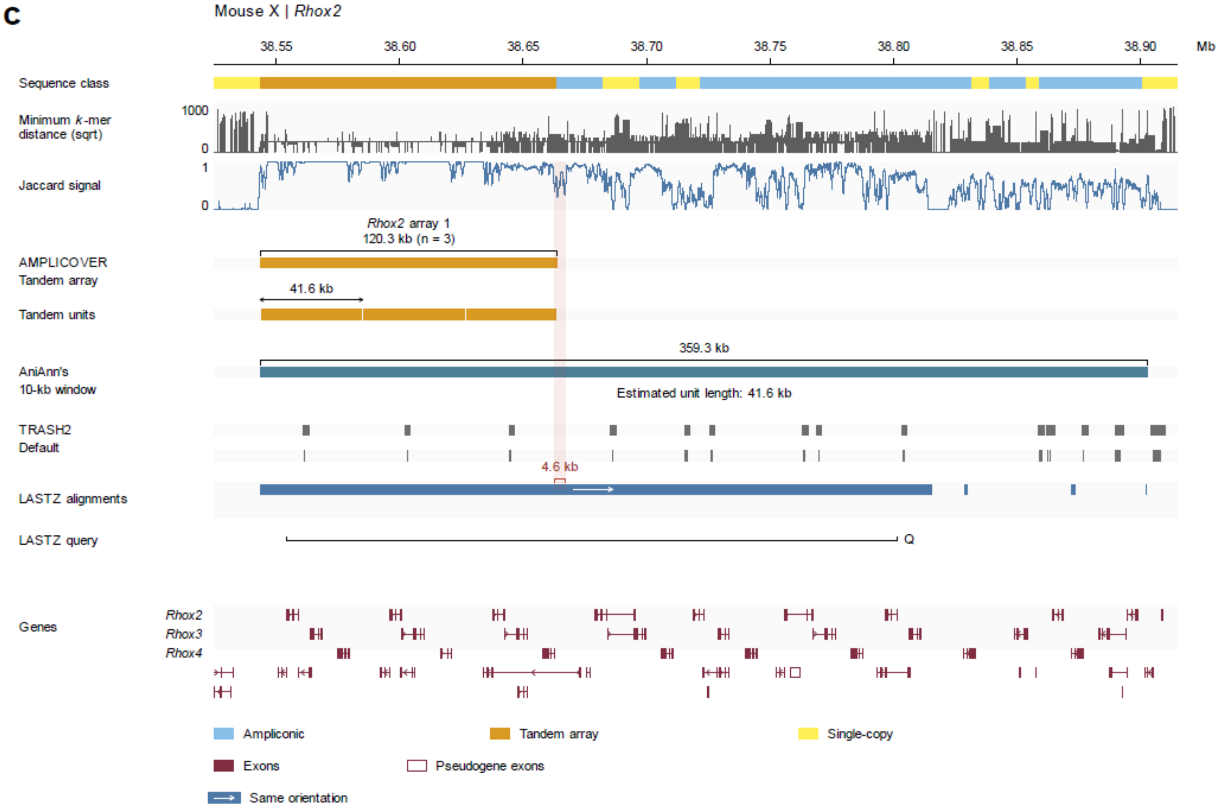


Mouse X | *Rhox2*
38.55
38.60
38.65
38.70
38.75
38.80
38.85
38.90
Mb
Sequence class
Minimum *k*-mer distance (sqrt)
1000
0
Jaccard signal
1
0
*Rhox2* array 1
120.3 kb (n = 3)
AMPLICOVER
Tandem array
41.6 kb
Tandem units
359.3 kb
AniAnn's
10-kb window
Estimated unit length: 41.6 kb
TRASH2
Default
4.6 kb
LASTZ alignments
LASTZ query
Q
Genes
*Rhox2*
*Rhox3*
*Rhox4*
Ampliconic
Tandem array
Single-copy
Exons
Pseudogene exons
Same orientation

#### Fig. S6 Comparison of tandem array detection on the human Y chromosome

Whole-chromosome self-comparison dot plot with array calls from AMPLICOVER, AniAnn’s (Sweeten et al. 2026), and TRASH2 (Wlodzimierz et al. 2023) under default settings. Orange bars indicate called array intervals; dotplot colors indicate estimated sequence identity.

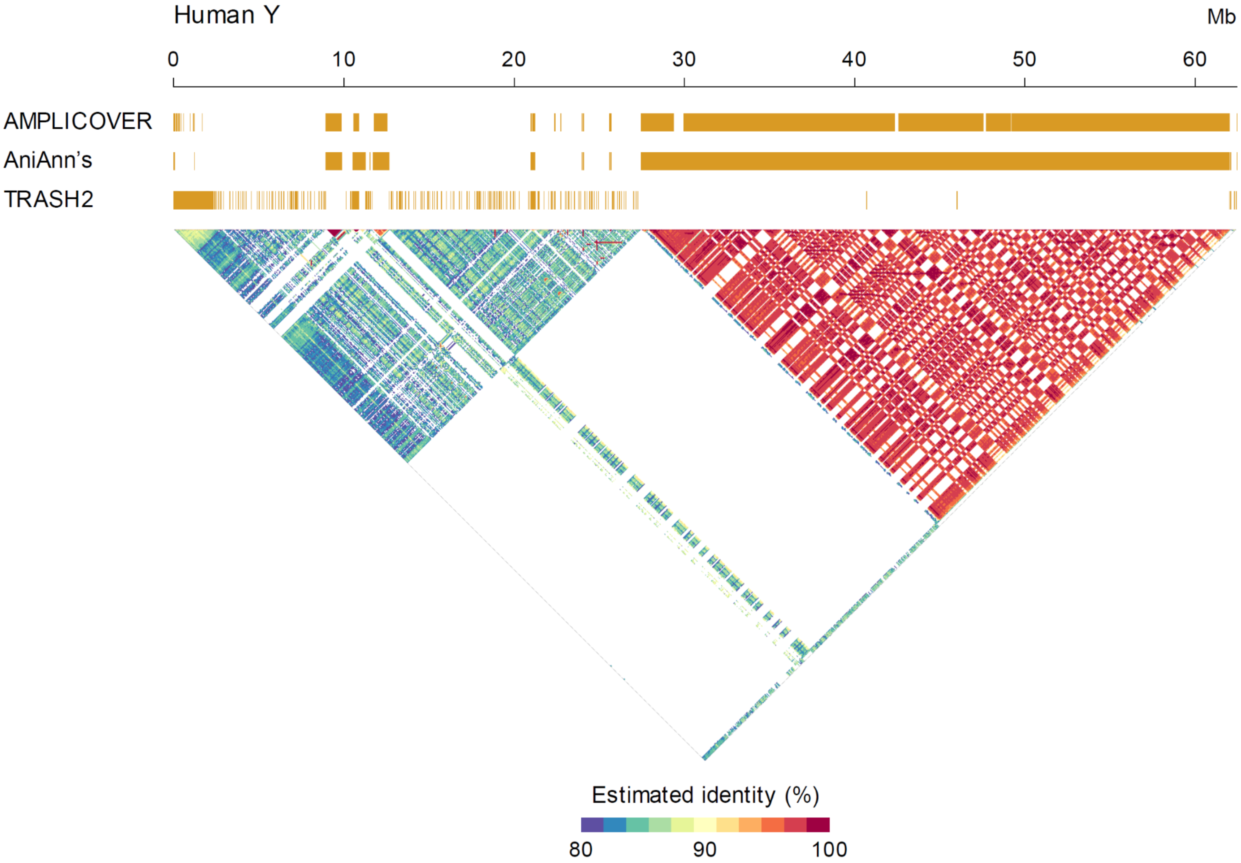

### Fig. S7. Tandem repeat annotation of the cattle Y centromere

Genomic view comparing tandem array annotations from AMPLICOVER, TRASH2 (Wlodzimierz et al. 2023) with a maximum repeat size of 10 kb and AniAnn’s (Sweeten et al. 2026) with default settings. Tracks show distances to the previous and next occurrences of identical canonical *k*-mers, AMPLICOVER sequence classes, the annotated centromere, and each tool’s array calls. Individual repeat units are shown for AMPLICOVER and TRASH2

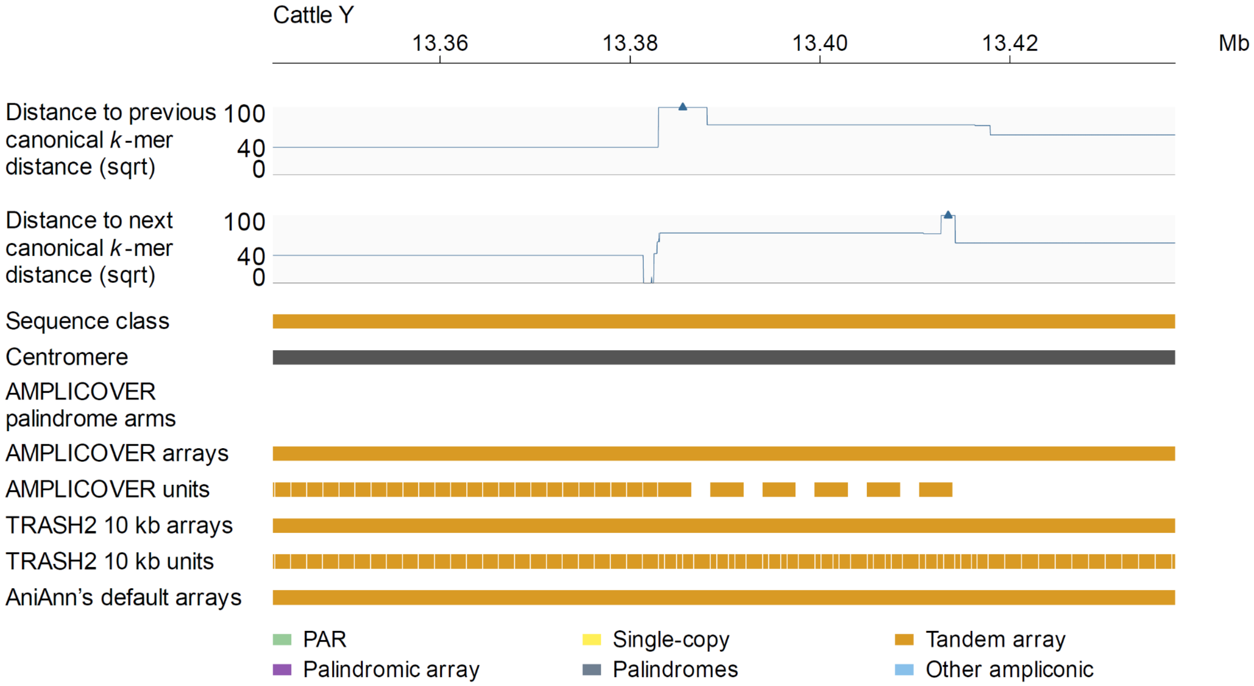

### Fig. S8. Palindromic arrays on the mouse X and Y chromosomes

**a**, Mouse X palindromic array. Tracks show distances to the previous and next occurrences of identical canonical *k*-mers, AMPLICOVER sequence classes, gene annotations, and palindrome arms identified by AMPLICOVER and PALINDROVER (Makova et al. 2024). **b**, A portion of the mouse Y palindromic array. The same tracks are shown. Arrows within arm segments indicate orientation.

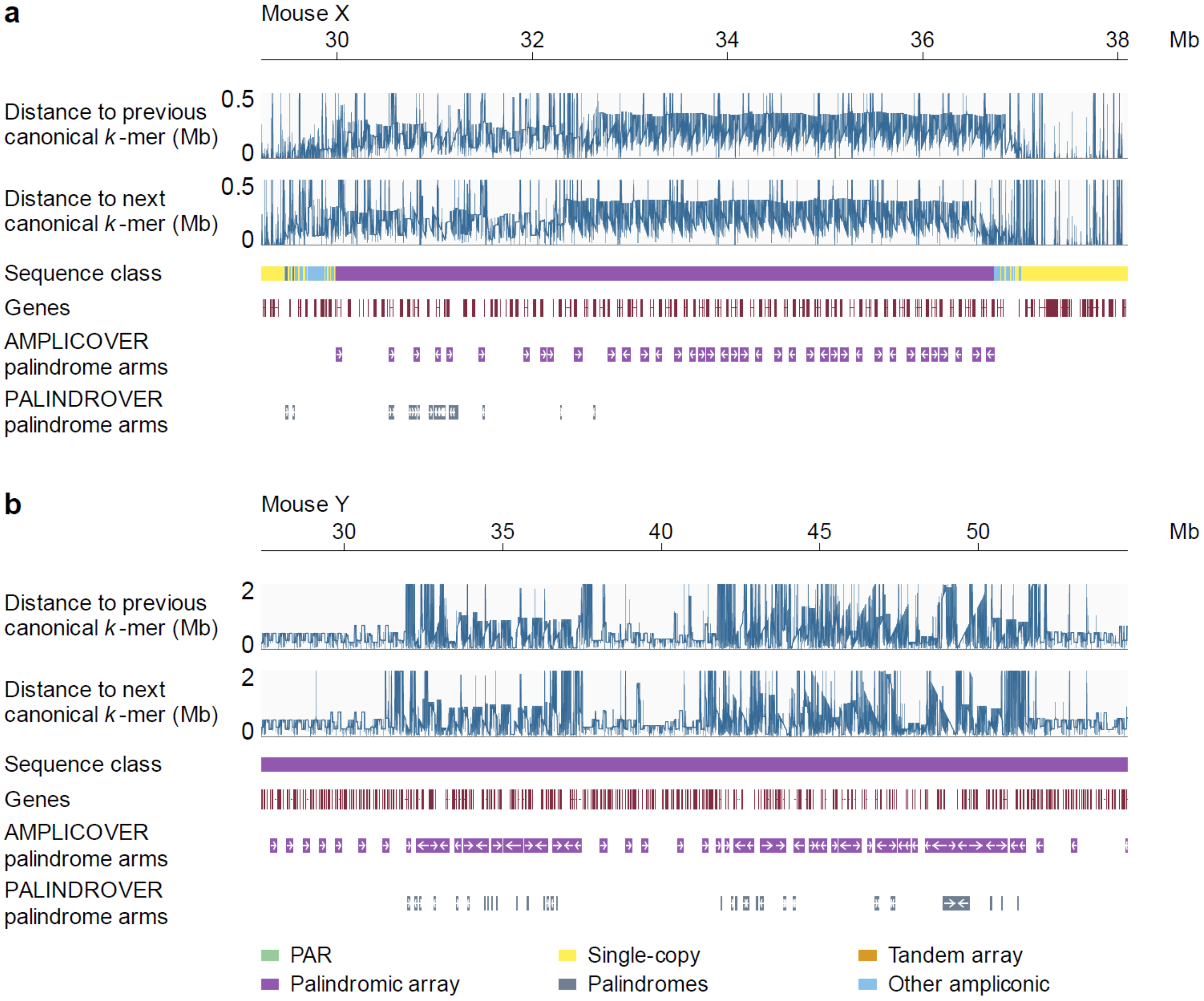

**Fig. S9 Tandem arrays at selected gene loci on the human and mouse X chromosomes**

**a**, Human *XAGE1* locus. **b**, Human *MIR514A–LOC101928863* locus. **c**, Mouse *Chm* locus. **d**, Mouse *Usp9x*-associated locus. Tracks show sequence classes, minimum *k*-mer distance on a square-root scale, the Jaccard signal, tandem arrays, and repeat units from AMPLICOVER. Palindromic arms are also shown in **a**, with white arrows indicating their orientations. Double-headed arrows indicate representative repeat-unit lengths.

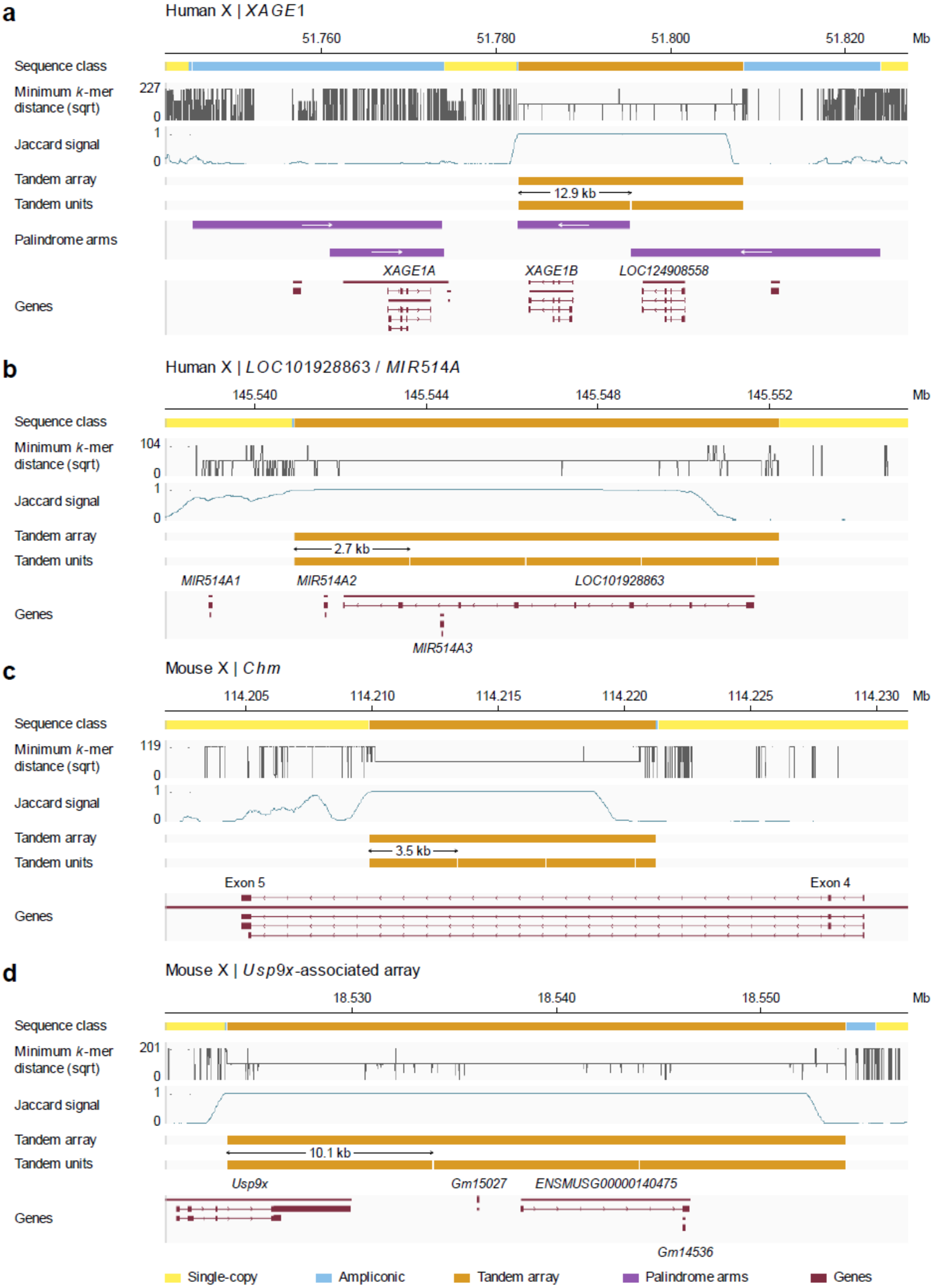

a
Human X | *XAGE1*
51.760
51.780
51.800
51.820
Mb
Sequence class
Minimum *k*-mer distance (sqrt)
227
0
Jaccard signal
1
0
Tandem array
12.9 kb
Tandem units
Palindrome arms
*XAGE1A*
*XAGE1B*
*LOC124908558*
Genes
b
Human X | *LOC101928863 / MIR514A*
145.540
145.544
145.548
145.552
Mb
Sequence class
Minimum *k*-mer distance (sqrt)
104
0
Jaccard signal
1
0
Tandem array
2.7 kb
Tandem units
*MIR514A1*
*MIR514A2*
*LOC101928863*
Genes
*MIR514A3*
c
Mouse X | *Chm*
114.205
114.210
114.215
114.220
114.225
114.230
Mb
Sequence class
Minimum *k*-mer distance (sqrt)
119
0
Jaccard signal
1
0
Tandem array
3.5 kb
Tandem units
Exon 5
Exon 4
Genes
d
Mouse X | *Usp9x*-associated array
18.530
18.540
18.550
Mb
Sequence class
Minimum *k*-mer distance (sqrt)
201
0
Jaccard signal
1
0
Tandem array
10.1 kb
Tandem units
*Usp9x*
*Gm15027*
*ENSMUSG00000140475*
Genes
*Gm14536*
Single-copy
Ampliconic
Tandem array
Palindrome arms
Genes

**Fig. S10 Palindrome arms and *k*-mer distance signal within the mouse Yq palindromic array.**

The 29–36 Mb interval is shown with distances to the next and previous occurrences of identical canonical *k*-mers and AMPLICOVER annotations. White arrows indicate palindromic arm orientations. Protein-coding genes are labeled. Distance signals are capped at 1 Mb.

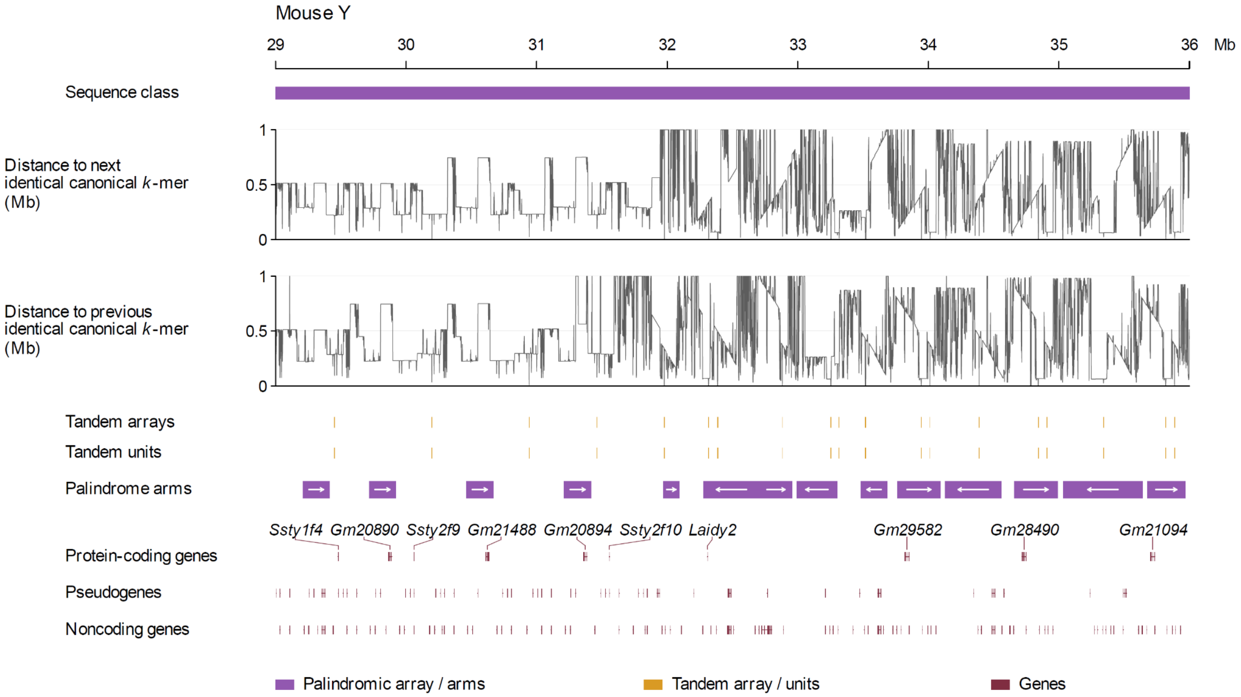

**Fig. S11. Effect of *k*-mer length on the separation of sequence classes on the cattle and human Y chromosomes**

Scatterplots show the shared k-mer fraction and within-chromosome single-copy *k*-mer fraction for 10-kb windows on the cattle Y (top) and human Y (bottom) chromosomes at $k$ = 21, 19, 17, 15, 13, and 11. Points are colored by sequence class. Solid lines separate PAR/Non-PAR homologous regions from other regions; dashed lines separate ampliconic and single-copy regions.

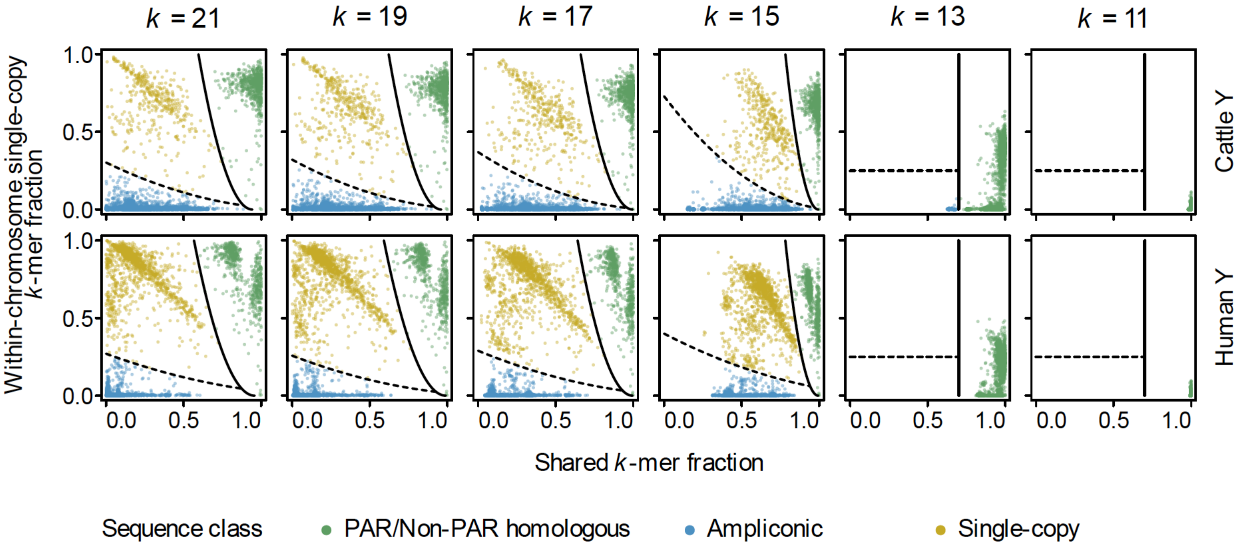

### SUPPLEMENTARY NOTES

#### Note S1. Discrepancies between single-copy and ampliconic sequence annotations on the human Y chromosome

On the human Y, 4.26 Mb was classified as single-copy by AMPLICOVER but ampliconic by a previous class annotation method (Makova et al., 2024). To investigate this discrepancy, we applied BLAST (Camacho et al. 2009) to 5-kb sliding windows with a 2-kb step across all AMPLICOVER-classified single-copy regions, following the previous method (Makova et al. 2024). Within the 4.26-Mb discordant sequence, BLAST supported only 0.33 Mb (7.69%) as ampliconic (i.e., multicopy; see Methods), whereas gap-merging and interval-filling rules classified 3.92 Mb (92.0%) as ampliconic. For example, the largest discordant interval (1.65 Mb at 7.29-8.94 Mb), accounting for 38.7% of the 4.26-Mb single-copy vs. ampliconic discrepancy, contained scattered BLAST-supported windows spanning only 0.14 Mb (8.4% of the interval), with a median contiguous span of 5 kb, equivalent to a single query window used in (Makova et al. 2024). Most of the remaining sequence was incorporated through gap merging (up to 100 kb) and interval filling. The second-largest discordant interval (1.039 Mb at 17.323–18.362 Mb), accounting for 24.38% of the discrepancy, contained only 19.8 kb of BLAST-supported windows (1.9% of the interval). This interval lay between arms of palindromes Q3 and Q4 annotated as ampliconic and contained no X-degenerate genes, which serve as markers of ancestral regions (Makova et al., 2024). The previous interval-filling rule therefore classified 1.018 Mb as ampliconic without being constrained by the 100-kb gap-merging limit. This filled portion was previously annotated as X-degenerate by (Rhie et al. 2023). The remaining intervals spanned 1.574 Mb (36.92% of the discrepancy), of which 10.80% had BLAST support and 88.48% was accounted for by gap merging and interval filling. Together, these results suggest that AMPLICOVER can miss highly divergent ampliconic fragments, but that most of the discrepancy with the published annotation reflects gap merging and interval filling of the previous annotations rather than direct multicopy homology support.
